# One genome, two connectomes: genetic encoding of synapse drive to specify environment-appropriate wiring

**DOI:** 10.64898/2026.11.26.769565

**Authors:** Ben Mulcahy, William Li, Mona D. Wang, Yaron Meirovitch, Chang Chang, Daniel Berger, Hongruo Zhang, Daniel Witvliet, Tosif Ahamed, Ishaan Singh Chandok, Sebastian Britz, Sebastian M. Markert, Anna M. Steyer, Yannick Schwab, Christian Stigloher, Stephan Preibisch, Jeff W. Lichtman, Guangwei Si, Mei Zhen

## Abstract

The form of neural wiring must be robust as well as appropriate for the environment. In resource-rich environments, *C. elegans* larvae rapidly mature into reproductive adults; otherwise, they enter dauer diapause, a state with physiology and behaviors adapted for survival and dispersal from harsh environments. By comparing the electron microscopic reconstruction of multiple dauers and non-dauers, we define two consensus connectomes that stereotypically differ in approximately 1/3 wiring partnerships. We show that these wiring differences result from changes in the availability and selectivity of neurite neighbors to form synapses, as well as how strongly wiring partners choose to connect. We further demonstrate that these changes are best quantified by synapse drive, represented as the density of synapses on available contact, and a pair of synapse drive changes have behavioral consequences. We propose that a connectome results from environment-informed genetic specification of synapse drive, the principal determinant of wiring partnership, among available neurite neighbors.

**Highlights:** The dauer nervous system is developmentally mature but distinct from the non-dauer

A framework to quantify consensus differences in neurite scaffold and synapse wiring

One genome generates multiple connectomes, in a state-dependent manner

Synapse density over available membrane contact differentiates consensus dauer and non-dauer connectomes

Genetic programs specify wiring partnerships by encoding state-dependent repertoires of synapse drives

## Introduction

As nervous systems are built during development, they form synaptic connections that establish functional modules^1^. While functional modules are flexibly enacted to execute innate and adaptive behaviors^2,3^, the wiring diagram itself is generally considered to be static, constraining paths of information flow within the system.

Assembly of a wiring diagram is a developmental process^4^. Development is governed by genetic programs that adapt to the environment^5,6^. This allows organisms to choose among developmental programs that generate different physiological and behavioral states suited for environmental conditions^7,8^.

To what extent may a wiring diagram, also called a connectome, make environment-informed wiring changes? What processes might underlie these wiring changes? *C. elegans* is well suited to address these questions: this animal is small and eutelic^9,10^, allowing acquisition and comparison of connectomes from multiple individuals. Its well-characterized alternative developmental programs^11,12^ offer the platform to compare connectomes across developmental states and environmental conditions^13–17^.

Environment determines how a juvenile *C. elegans* larva chooses between two developmental programs: resource-rich conditions facilitate a rapid succession through four larval molts (L1 to L4) into reproductive adulthood, while resource-limited conditions promote formation of a growth-arrested larval variant, the dauer^11,12^. With remodelled physiology and modified behaviors, dauers are optimized to survive and escape resource-limited or hostile environments^18^.

Dauers can also be induced by genetic mutations, and the molecular pathways that environmental signals act upon are known^19^. Genetic perturbation of insulin signaling, for example, overrides environmental signals. Larvae with reduced insulin receptor (DAF-2) activity, *daf-2(lf)* mutants, choose the dauer path regardless of environments^20,21^. These molecular switches are leads to mechanisms that underlie environment-informed wiring changes.

Previously, using volume electron microscopy (vEM), we reconstructed the wiring diagrams of the central nervous system of eight individuals^14^, and the anterior motor circuity of five individuals^22^, as they progressed through the non-dauer developmental program. This work allowed us to establish stringent quality criteria for vEM datasets and to build rigorous frameworks to compare connectomes across multiple individuals.

In this study, we contribute new vEM volumes from four dauers, three induced by a resource-limited environment and one by the *daf-2(lf)* genetic mutation. We establish new methods to characterize and compare connectomes at three levels: synapse count, neurite proximity, and synapse density over available membrane contact, between each neuron pair. The following conclusions emerged from these comparisons.

Dauer connectomes are mature networks. Across multiple criteria, including neuron count, neurite morphology, and network connectivity of the central nervous system and locomotory circuitry, the dauer nervous system has reached developmental maturity, with selective delay for neurons involved in reproductive function.

Dauers remodel core chemical synapse wiring. By comparing chemical synapse counts between neuron pairs, we identified consistent differences in ∼35% of wiring partners that distinguish the connectome by the physiological, dauer or non-dauer, state.

Dauers alter their repertoire of available physical partners for synapse formation. By comparing physical proximity between neuron pairs, we identified a set of neurons that remodel neurite morphology, driving consistent changes in ∼23% of physical partners between the dauer and non-dauer state.

Dauers remodel wiring through both maintained and altered physical partners. By comparing neuron pairs that change synapse connectivity and physical proximity, we found that ∼30% of wiring changes coincide with altered proximity relationships created by remodelled neurite morphology. ∼70% of stereotypic wiring changes take the form of adding and pruning synapses between neurites with maintained proximity.

Proximity provides opportunities for but does not determine wiring. Only ∼20% of new proximity partners consistently host chemical synapses, similar to the baseline fraction of physical partners that become wiring partners in the dauer and non-dauer connectomes.

Because proximity permits but does not dictate wiring, we represented the propensity of a physical contact to form wiring with synapse density over available physical contact. This parameter, which we termed synapse drive, differentiates the dauer and non-dauer connectomes similarly to connectivity. Synapse drive aligns with the molecular compatibility or chemoaffinity model of synaptic specification^23^,

Finally, dauer rewiring involves changes not only in structural connectivity, but also functional connectivity. An interneuron RIC switches its main postsynaptic partner between dauers and non-dauers, despite maintaining physical contact with both neurons in both states. We show that RIC activation leads to behavioral and postsynaptic activity changes consistent with not only remodelled connectivity, but also changed valence of the remodeled connection.

These findings point towards one principle: synaptogenesis is a highly selective, developmentally programmed process. Molecular compatibility between selected physical partners determines synapse density, directionality, and valence, thus the structural and functional connectivity of a connectome. By re-programming the molecular determinants of wiring specificity between neuron pairs, one genome encodes alternative connectome states adapted for different environments.

## Results

### Non-dauer datasets

We generated the developmental series for wildtype non-dauer central nervous system and anterior motor circuitry in previous studies^14,22^ (Figure 1A, 1B). These EM volumes spanned the nerve ring (NR), the retrovesicular ganglion (RVG), and the anterior nerve cord (Figure 1B), anatomical regions delineated by stereotypical landmarks (Figure S1A). They were re-analyzed for comparison with dauer datasets generated in this study (Table 1).

**Figure 1:**
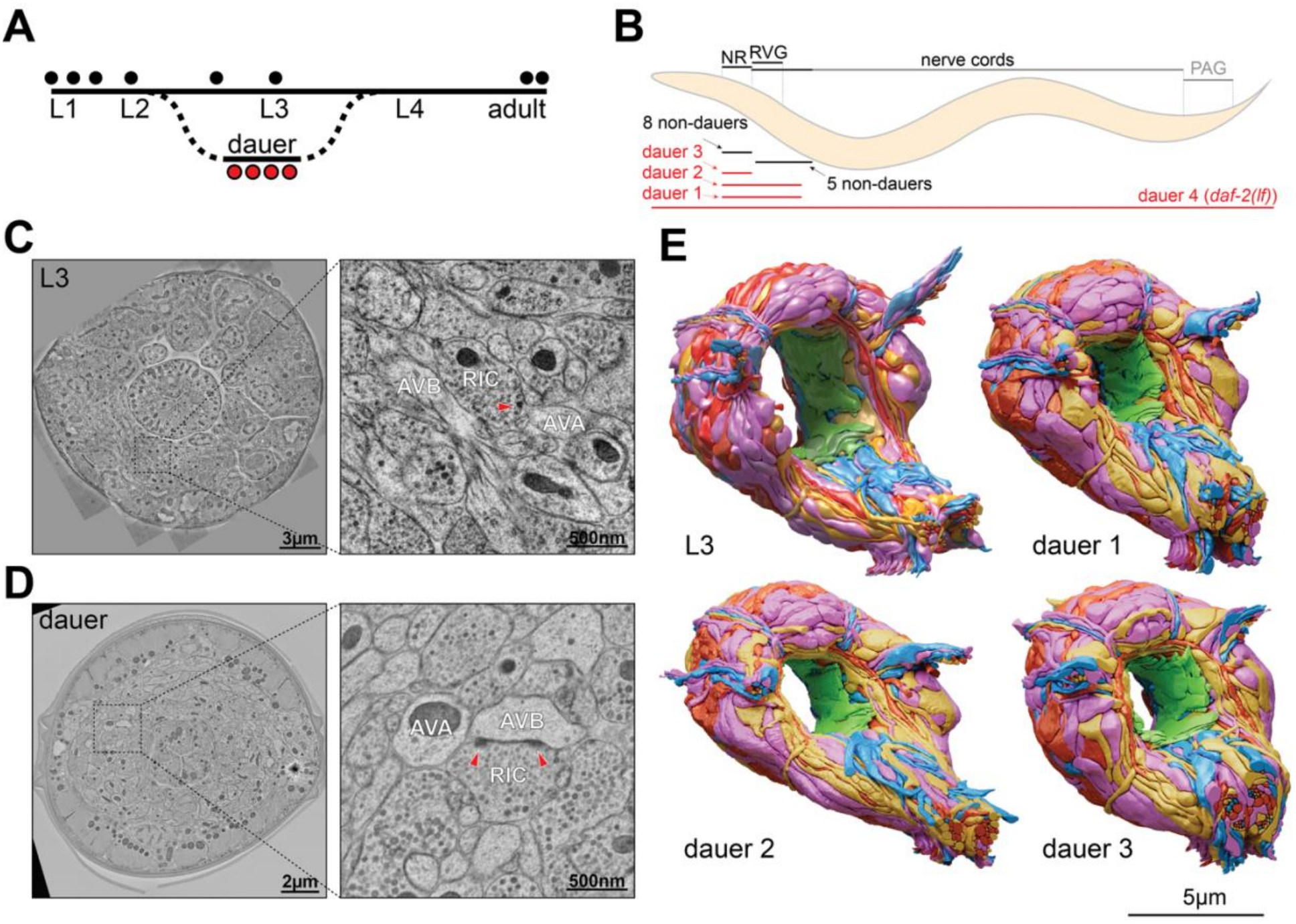
Connectomics datasets of *Caenorhabditis elegans* through non-dauer development and in dauer diapause. (A) Developmental series of the vEM datasets. Non-dauer datasets were published^14,21^; each black circle denotes a wildtype animal and the position denotes the animal’s developmental age. Dauer datasets were generated for this study. They are represented by red circles, one for each dauer, without specific time order. (B) A cartoon illustration of regions covered by the vEM datasets. All animals are wildtype except for dauer 4, which carries a *daf-2(lf)* mutation. NR: nerve ring; RVG: retrovesicular ganglion; PAG: preanal ganglion. (C) A cross-section electron micrograph of a L3 larva, with an overview (left) and enlarged view of a region inside the nerve ring (right). RIC, an interneuron, makes a chemical synapse to a premotor interneuron AVA. Red arrowhead denotes presynaptic dense projections inside RIC, at the center of active zones where synaptic transmission occurs. (D) A cross-section electron micrograph of a dauer, in similar layout as panel C. The RIC interneuron makes two synapses to another premotor interneuron AVB. In both L3 and dauer, both AVA and AVB reside within physical proximity of RIC but RIC’s wiring preference is remodeled. (E) Three dauer datasets support volumetric reconstruction of the brain neuropil, compared here with an L3 non-dauer larva. The overall morphology of the dauer nerve ring is similar to that of non-dauers.

**Table 1:** Datasets used in this study. Non-dauers were originally published by Witvliet et al., 2021 and Mulcahy et al., 2022 and re-analyzed for this study. Dauer datasets were generated for this study. All datasets were wildtype (N2 Bristol strain), except for dauer 4 which carried the *daf-2(e1370)* temperature sensitive partial loss-of-function mutation. Abbreviations: ATUM-SEM: automated ultramicrotome-based scanning electron microscopy^91^; TEM: transmission electron microscopy^92^; AT-SEM: array tomography scanning electron microscopy^80^; FIB-SEM: focused ion beam scanning electron microscopy^93^.

| **Dataset** | **Genotype** | **Estimated age (hours after hatching)** | **Imaging modality** | **Pixel size (xyz nm)** | **Central nervous system** | **Motor circuit** |
|---|---|---|---|---|---|---|
| L1-1 | wildtype | 0 | ATUM-SEM | 1x1x30 | Connectivity + morphology | Connectivity + morphology |
| L1-2 | wildtype | 5 | TEM | 0.64x0.64x50 | Connectivity + morphology | - |
| L1-3 | wildtype | 8 | ATUM-SEM | 1x1x30 | Connectivity + morphology | - |
| L1-4 | wildtype | 15 | TEM | 1.4x1.4x70 | - | Connectivity + morphology |
| L1-5 | wildtype | 16 | ATUM-SEM | 1x1x30 | Connectivity + morphology | Connectivity + morphology |
| L2-1 | wildtype | 18 | ATUM-SEM | 2x2x30 | - | Connectivity + morphology |
| L2-2 | wildtype | 23 | ATUM-SEM | 2x2x30 | Connectivity + morphology | Connectivity + morphology |
| L3 | wildtype | 27 | TEM | 0.768x0.768x50 | Connectivity + morphology | - |
| Adult-1 | wildtype | ~45 | ATUM-SEM | 2x2x30 | Connectivity + morphology | - |
| Adult-2 | wildtype | ~45 | TEM | 1.325x1.325x50 | Connectivity only | - |
| Dauer-1 | wildtype | ~80h | AT-SEM | 2x2x50 | Connectivity + morphology | Connectivity + morphology |
| Dauer-2 | wildtype | ~80h | AT-SEM | 2x2x50 | Connectivity + morphology | Connectivity + morphology |
| Dauer-3 | wildtype | ~80h | FIB-SEM | 5x5x8 | Morphology only | - |
| Dauer-4 | *daf-2(e1370)* | ~80h | TEM | 3.1x3.1x70 | Connectivity only | - |

For the brain circuitry (NR and RVG), non-dauer series include eight chemical synaptic wiring diagrams and seven neurite scaffolds from six larvae and two adults^14^ (Figure 1B; Figure S1B). For the motor circuitry, they include chemical synaptic wiring and neurite organization of the anterior nerve cord motor neurons from five larvae^22^ (Figure 1B).

Our previous analyses revealed that the brain and motor circuitry mature at different times and by different rules. In newborn larvae, the brain’s neuropil organization and many wiring partnerships have already been established^14^. By contrast, the juvenile locomotory circuit is rudimentary, and is rebuilt as post-embryonic motor neurons are born through neurogenesis in the larva^17,22,24^. These two regions provide complementary benchmarks to evaluate the maturation state of the dauer nervous system.

### Dauer datasets

We generated four new EM dauer datasets with sufficient quality for comparison with our non-dauer datasets (Figure 1A to 1E). To identify wiring changes associated with the dauer state, these datasets include three wildtype dauers, induced by resource-limited environment and one *daf-2(lf)* dauer, induced by genetically reduced insulin signaling activity.

For each EM volume, we identified all cells. Because these datasets vary in imaged regions and by imaging modalities, they have varied suitability for comparisons (Figure 1B; Table 1). Two wildtype datasets (dauer 1 and dauer 2) span the nerve ring (NR), the retrovesicular ganglion (RVG), and anterior motor circuitry; they support quantitative comparison of both brain and motor circuit’s morphology and wiring. The third wildtype dataset (dauer 3) spans the nerve ring and supports only comparison of brain morphology. The *daf-2(lf)* dauer (dauer 4) spans the entire animal^25^ and supports only comparison of brain wiring.

Connectomes vary by individuals^14^. In this study we focus on stereotypic wiring differences that distinguish connectomes between dauers and non-dauers.

### The dauer nervous system is developmentally mature

A larva’s decision to activate the dauer developmental program begins before the end of the first larval (L1) stage^12,26^, when postembryonic neuron birth and wiring integration are ongoing^9,17,22,24^. This raises the first question: does a dauer-bound larva arrest its nervous system maturation?

We answered this question by comparing the dauer and non-dauer EM volumes.

First, dauers complete postembryonic neurogenesis (Figure 2A and 2B). A wildtype hermaphrodite hatches with 220 neurons (excluding CANL/R); 80 more are added post-embryonically^9^. In dauer 4, which spans an entire *daf-2(lf)* dauer, all 300 neurons were identified, each with its matching counterpart in the adult nervous system (Figure 2A). In all wildtype dauers (dauers 1, 2 and 3), all postembryonic neurons expected to reside in the imaged regions were identified (Figure 2C). Consistent with the EM observation, all dauer neurons express cellular markers^27^ except for VC and HSN, two classes of motor neurons involved in egg-laying (Figure 2B).

**Figure 2:**
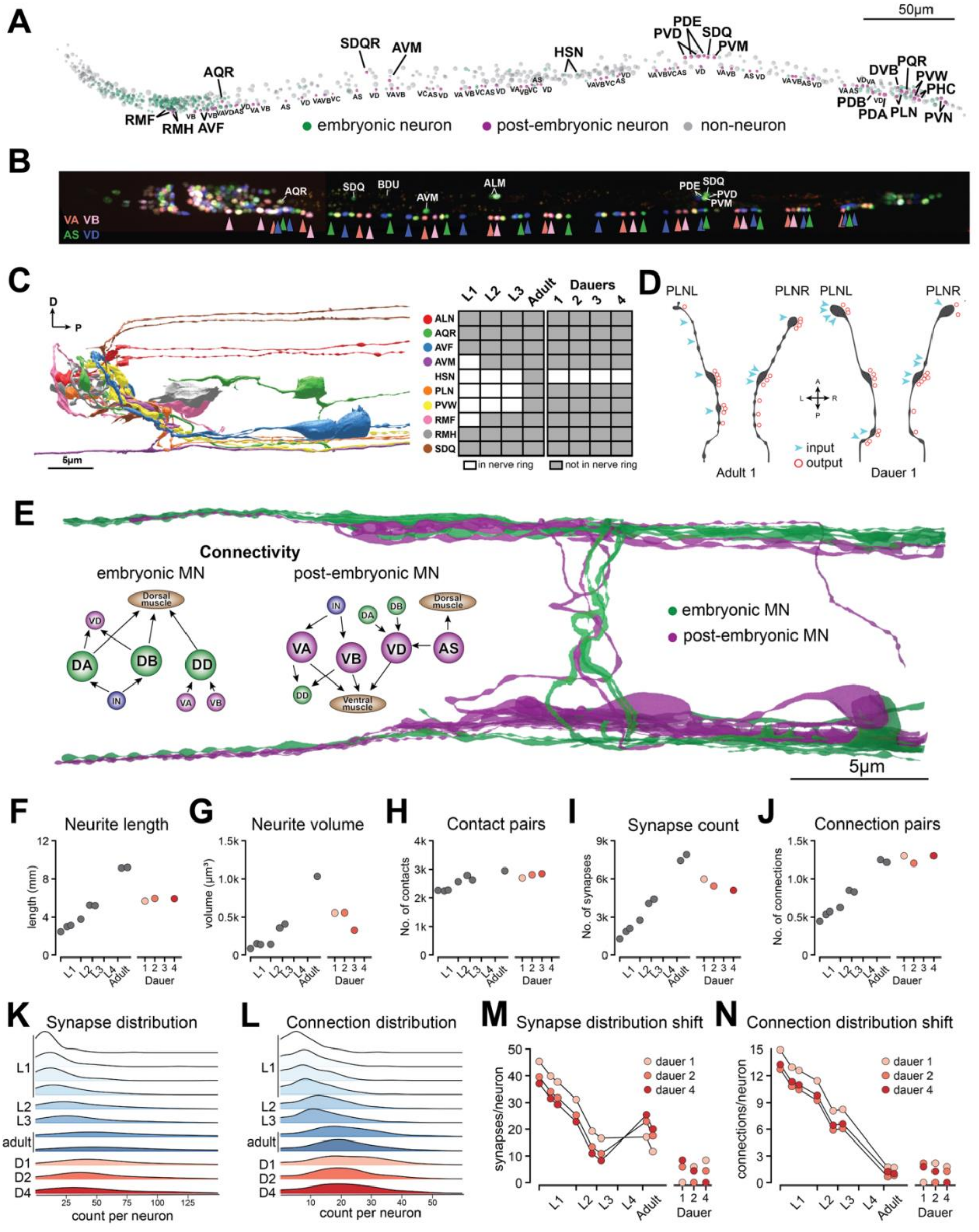
The dauer nervous system is developmentally mature. (A, B) Neurogenesis is complete in dauers. (A) In the dauer 4 *daf-2(1f)* EM dataset, we identified all neurons. Nuclei of neurons that are born before hatching (embryonic neurons) are shaded green; nuclei of neurons that are born after hatching (postembryonic neurons) are shaded magenta. (B) A dauer carrying a combinatorial fluorescent neuronal fate marker^27^ shows marker expression for all body motor neurons except VC, a class of motor neurons that participate in egg-laying. Somas of postembryonic ventral cord motor neurons are labelled, along with select midbody neurons. (C, D) Postembryonic neurite outgrowth and wiring is mature in the dauer brain. (C) All postembryonic neurite outgrowth except for HSN is complete in dauers. Left panel denotes the volumetric reconstruction of neurites of post-embryonic neurons in the nerve ring. Right panel denotes the timeline of entry of the neurites of postembryonic neurons into the nerve ring. The HSN somas are born in embryos but do not extend neurites into the nerve ring until adulthood. In dauers, the only missing nerve ring neurite is HSN. (D) Reconstructed morphology and connectivity of a symmetric left-right pair of postembryonic neurons, PLN, are similar between the adult and dauer. (E) Body motor neurons complete neurite outgrowth and wiring maturation in dauers. Reconstruction of a dauer anterior motor circuit shows mature morphology and connectivity of embryonic (green) and postembryonic (magenta) motor neurons. Connectivity diagrams are simplified to show only neurons involved in the canonical motor circuit. Complete wiring is shown in Figure S2. (F-J) The dauer brain shows larva-sized anatomy but adult-like connectivity. (F) Total neurite length in the nerve ring increases across non-dauer development, with dauers having similar total length compared to L3 larvae. (G) Neurite volume shows a similar trend to neurite length. (H) The number of unique neuron-neuron contacts in the nerve ring. (I) The total number of synapses. (J) The number of unique neuron-neuron connections in the nerve ring. (K-L) Distribution of synapse counts (K) and unique connection counts (L) for each neuron in non-dauers and dauers. (M, N) Quantification of the difference in the distribution of synapses and connections per neuron between dauers and non-dauers using Wasserstein distance analyses. These analyses compared the shift required to convert the distribution profiles of dauer 1, dauer 2 and dauer 4 into profiles resembling each dataset. Dauer synapse distributions were most similar to third larval stage non-dauers (M), while dauer connection distributions were most similar to adults (N).

Second, dauers complete most postembryonic wiring integration in the brain (Figure 2C and 2D). The adult nerve ring consists 179 neuronal processes^13,14^. 17 neurites from 10 neuronal classes enter the nerve ring across postembryonic stages (Figure 2C). In all dauers, neurites from all but one, the HSN class motor neurons involved in egg-laying, are present in the nerve ring (Figure 2C). These neurites exhibit adult-like morphology and wiring patterns (Figure 2D).

Third, dauers have a mature locomotory system (Figure 2E; Figure S2). In the newborn L1, the locomotory system has 22 motor neurons of 3 classes. This system is expanded and rewired by the addition of 47 motor neurons of 5 classes at the end of L2^17,22,24,28^. In dauers, all postembryonic motor neurons are present (Figure 2A). Their locomotor circuitry exhibits adult-like morphology and wiring patterns (Figure 2E; Figure S2).

Dauers do, however, selectively pause maturation of the egg-laying circuitry. In non-dauers, three neuron classes, HSN, VC and PVP, undergo maturation events dedicated to egg-laying towards the of larval development^29–31^. These events are missing in all dauers: HSN neurites were absent from the nerve ring (Figure 2C); VC soma, though generated in the embryo, had not initiated neurite outgrowth or identity marker expression (Figure 2A and 2B); PVP neurites lacked a mid-body branch that projects to vulval epithelium^31^, a non-neuronal tissue that has not yet differentiated in dauers^32^.

Dauer-bound animals thus continue and complete postembryonic cellular and wiring maturation, while selectively withholding maturation events dedicated to reproduction.

### The dauer brain connectome exhibits mature network properties

Because dauers complete most postembryonic neurodevelopment, we further examined anatomic and network properties of the brain.

The overall shape of the nerve ring is preserved between dauers and non-dauers (Figure 1E; Figure S1B and S1C). Along the non-dauer path, the nerve ring increases in anatomic size (Figure 2F, 2G and 2H) and synaptic connectivity (Figure 2I and 2J). By most anatomical features, including total cable length (Figure 2F), neuropil volume (Figure 2G), and synapse count (Figure 2I), dauer brains are comparable to the second or third stage larvae (L2 or L3). However, by contact partner count (Figure 2H) and wiring partner count (Figure 2J), dauer brains resemble adults.

During non-dauer development, an increase in synapse count (Figure 2I) and connection count (Figure 2J) is accompanied by a broadened distribution across neurons (Figure 2K and 2L). Despite the dauer’s larva-scaled synapse counts (Figure 2I) and synapse counts per neuron (Figure 2K and 2M), connections are distributed across neurons similarly to adults (Figure 2L and 2N). With a larva-size scaffold and fewer synapses, dauer brains build networks with connectivity densities and distributions similar to mature adults.

Therefore, larvae embarking on the dauer path do not pause neurodevelopment. When they become dauers, they have completed postembryonic neurogenesis, assembled the locomotory circuit in the adult-form, and built a brain network that resembles a mature network in the number of connections and how they are distributed. By decoupling anatomic growth and network maturation, the dauer nervous system achieves a distinct state of maturity.

### Dauers remodel core brain circuitry

The dauer nervous system resides at a mature but distinct state from non-dauers, raising the next question: how might the wiring deviate from that of non-dauers?

Connectomes of isogenic non-dauers harbor inter-individual variability^14^. Dauer datasets exhibit a comparable degree of individual variability (Figure 3A; Figure S3; Table 3). Here we sought consensus wiring differences that distinguish the dauer and non-dauer connectomes.

**Figure 3:**
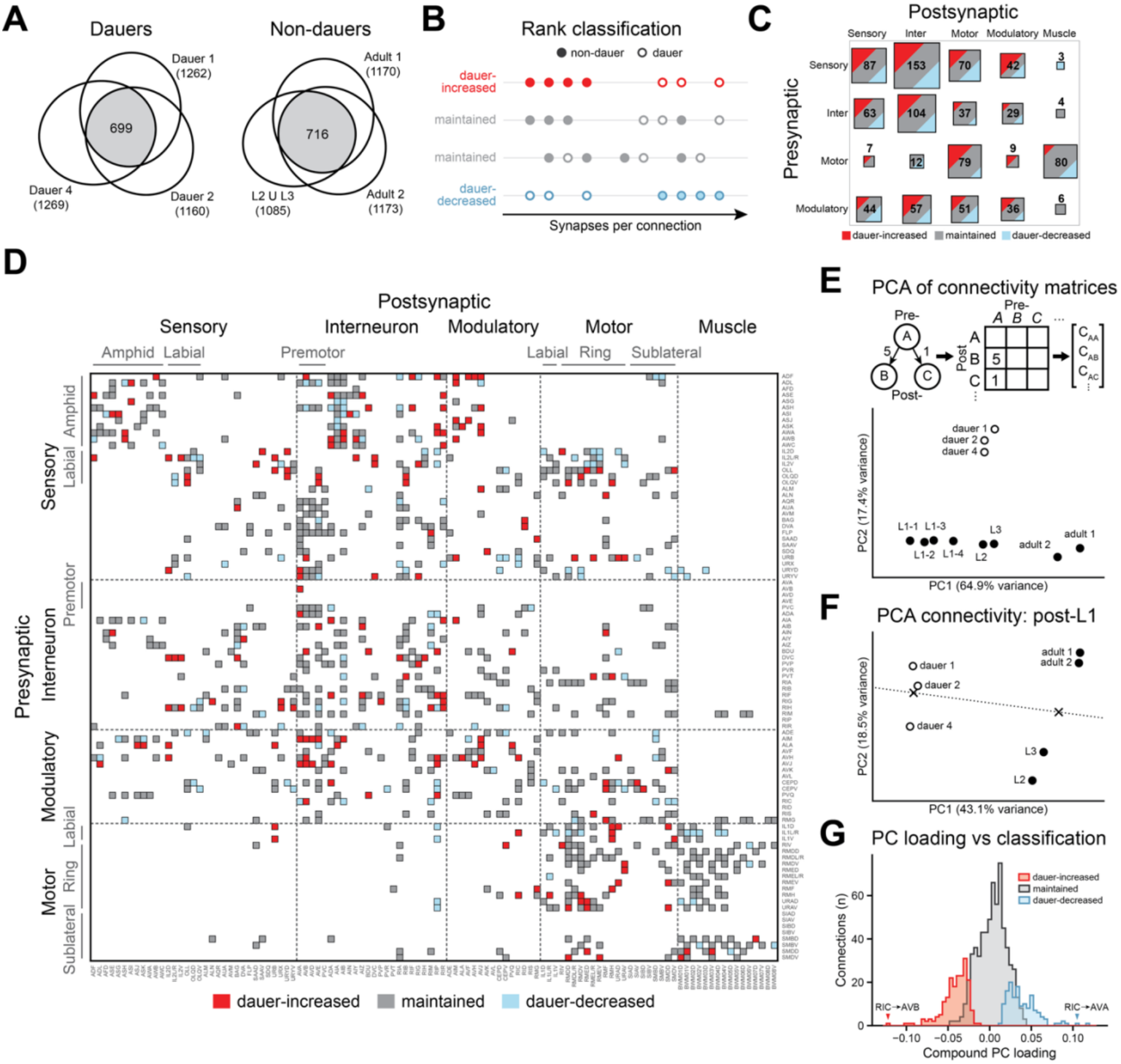
Dauer brain circuitry is wired differently from non-dauers. (A) Individual wiring variability among dauers and non-dauers. Only consistently present wiring pairs in either group, denoted by the intercept, are further classified for wiring changes. Non-dauer connections include adults and the union of L2 and L3 larvae, which were combined to compensate for sparser larval connectivity. Dauer connections include environment- and genetically-induced dauers. (B) Initial classification of a connection as dauer-increased, dauer-decreased, or maintained by rank tests applied to synapse count pooled from left-right members of the same cell class. To be increased or decreased, all members in one group have higher or lower value than in the other group; others are maintained. Borderline cases were curated manually for final assignment. (C) Distribution of dauer-increased and dauer-decreased connections across circuit layers. Size of each square and color-coded fractions correspond to the total number (denoted inside the square) and fractions of each connection class in each group. (D) An adjacency matrix showing each connection, of the consensus dauer and non-dauer connectome, color-coded by being maintained (grey), dauer-increased (red), or dauer-decreased (blue). Table 2 lists individual cell ID by row and column order in the matrix. (E) Each connectome was represented as a single vector matrix of synapse counts between all directed neuron pairs and compared by PCA. PC1 corresponds with developmental age; PC2 separates dauers from non-dauers. (F) PCA of the three dauer and four post-L1 non-dauer connectomes. PC1 separates dauers and non-dauers; PC2 correlates with developmental age. Crosses intersected with a dotted line correspond to the dauer and non-dauer centroids in a combined PC space. (G) A histogram of compound PC loading of all classified connections that comprise the two consensus connectomes in panel D. Compound co-efficient values correspond to values by the dotted line in panel F. The connections between RIC and AVA or AVB are highlighted, as an example of a connection switch between states.

Dauer-state wiring changes manifest in two forms. One is binary, a wiring pair uniquely present in either the dauer or non-dauer group; the other is a change in wiring strength, proxied by either increased or decreased synapse count of a connection. We captured both forms by comparing the synapse count of connections that are present consistently in either group (Figure 3A).

Using pooled synapse counts between left-right symmetric neuron pairs (Table 2), we classified each connection based on the rank order of its synapse weight (Figure 3B; Methods). In total, 716 connections are preserved in non-dauers and 699 connections are present in all dauers (Figure 3A). Connections with synapse counts higher in all dauers than non-dauers are classified dauer-increased, whereas connections with synapse count lower in all dauers are classified dauer-decreased. The remaining connections were classified as maintained unless manual curation led to re-classification (Figure 3B; Table 3).

Consensus dauer and non-dauer connectomes maintain 633 connections, but gain or strengthen 194 connections and prune or weaken 146 connections, respectively, in the dauer state. Wiring changes are present across circuit layers, involving both feed-forward and feed-back connections and all neuron types (Figure 3C and 3D). They include core interneuron connections that form in the embryo and remain stable along the non-dauer path^14^.

To further characterize wiring variances without restricting to selected sets of connections, we applied principal component analysis (PCA) to synapse-weight matrices of connectomes (Figure 3E). Eleven connectome datasets separate along two major axes that together account for 82% of total variances (Figure 3E; Table 3). The first PC ordered eight non-dauers by developmental age; three dauers aligned with L2/L3, when the dauer and non-dauer developmental paths diverge. The second PC separated the dauers and non-dauers.

The dauer nervous system represents a mature network. To separate dauer versus non-dauer state variance associated with early developmental maturation, we performed PCA with three dauer and four post-L1 non-dauer connectomes. In this comparison, first two PCs explained 62% of total variance, with PC1 separating dauers and non-dauers and PC2 sorting the developmental age (Figure 3F). Using a compound co-efficient from first two principal components, all connections were sorted by their contribution to dauer-related connectome differences (Figure 3F; Table 3)

This principal component-based sorting agreed well with our earlier classification of wiring pairs. Dauer-increased and dauer-decreased connections cover all high PC loading pairs whereas maintained connections dominate low PC loading pairs (Figure 3G). A noticeable fraction of dauer-decreased connections had low PC loadings (Figure 3G). We found them to have low synapse counts in both groups so that while these consistent wiring changes may bear biological significance, their contribution to overall wiring variance is low (Table 3).

Thus, amid the backdrop of inter-individual variability, there are consistent wiring differences that distinguish the two connectome states. In total, dauers consistently rewire ∼35% of brain circuitry to form a mature, stable connectome state that is distinct from non-dauers.

### Majority of wiring changes takes place on maintained physical contacts

A neuropil forms the physical scaffold that both permits and constrains wiring partnerships. Wiring changes in the dauer brain raised a mechanistic question: does a dauer rewire by changing neurite neighborhood relationships, or by changing the likelihood of given neighbors to form synapses?

To address this question, we first developed a method that quantifies neighborhood changes and is robust against differences in methodologies applied to generate individual datasets (Methods). After volumetric segmentation, each neurite mesh was scaled to a registration volume and converted into a point cloud by even sampling. For each point, all points within a set proximity radius were identified as its neighbors. Physical proximity between two cells is represented by a proximity score, the average of the number of point pairs, one from each cell, that lie within each other’s neighborhood. Physical contact matrices comprise pair-wise proximity scores pooled from neurons of the same class (Figure 4A; Table 4).

**Figure 4:**
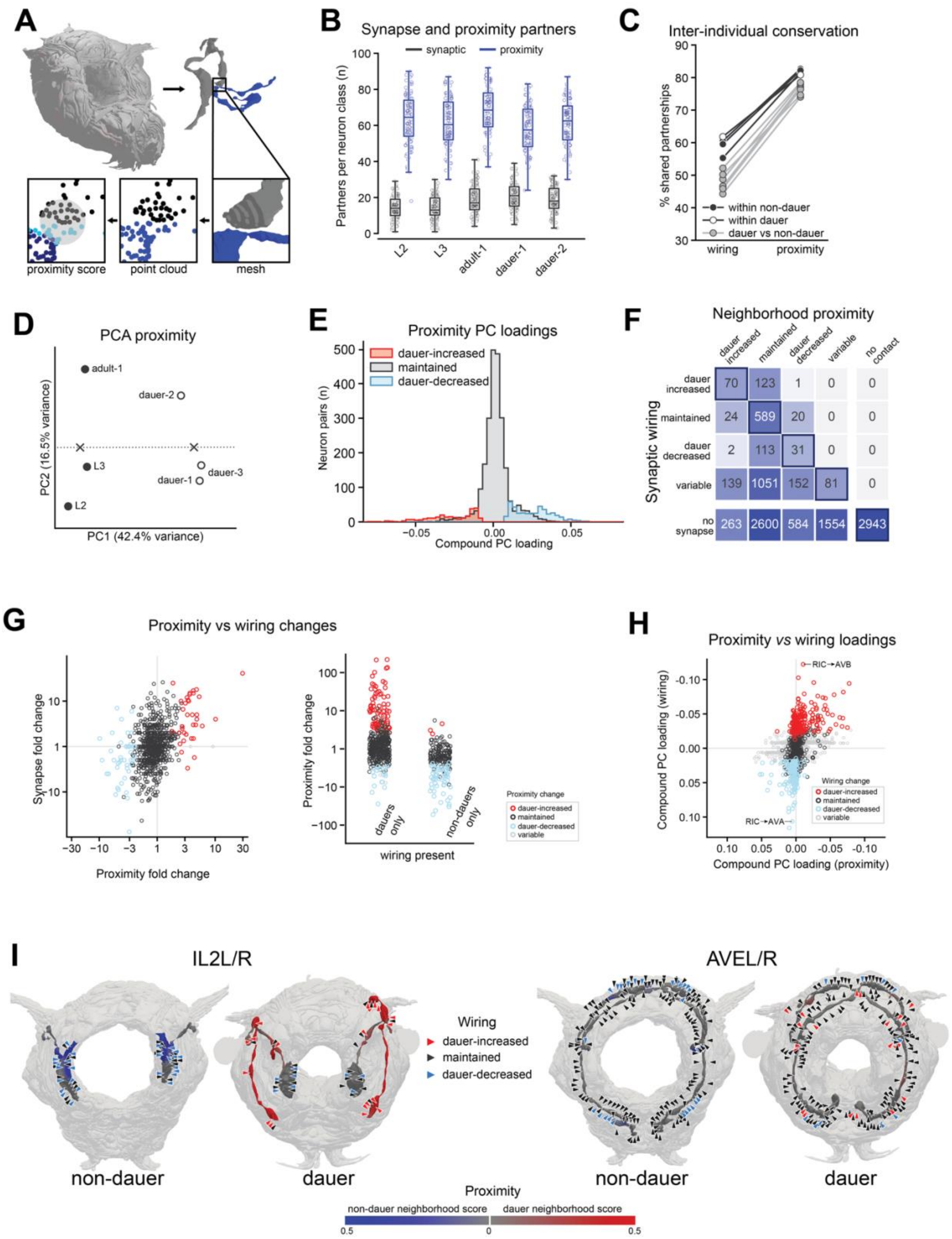
Wiring changes take place on maintained physical contact and a selected, small number of new physical partners. (A) An illustration of how proximity scores are generated. After segmentation and scaling, each neuron mesh is evenly sampled and converted into point clouds. A search sphere is drawn around each point, and points from other neurons within the sphere are counted as neighbor points. Average of neighbor points from Cell A to B and from Cell B to A becomes their proximity score. (B) The number of wiring and proximity partners for each neuron in the post-L1 datasets that support simultaneous wiring and proximity quantification. (C) The percentage shared wiring and proximity partners by pair-wise comparison among all datasets in panel B. (D) PCA of the dauer vs post-L1 non-dauer proximity matrices. PC1 separated datasets by the dauer and non-dauer state, while PC2 correlates with sample’s developmental age. Crosses intersected with a dotted line correspond to the centroids of dauer and non-dauer datasets used to compute the compound PC values. (E) Neuron pairs classified to consistently increase (red), decrease (blue), or maintain (grey) proximity scores in the dauer state, overlaid with their compound coefficients. (F) A matrix with neuron pair numbers classified as dauer-increased, dauer-decrease, and maintained wiring and proximity partners. (G) Consensus fold change by mean proximity scores and mean synapse counts between the dauer and non-dauer states for each circle denotes a neuron pair, color-coded by its proximity classification. The left panel includes neuron pairs with synaptic connectivity in both dauers and non-dauers, while the right panel shows neuron pairs with connectivity in only one group. (H) Neuron pairs that form physical contact (proximity score) and connections (synapse counts) in both states (left panel), whereas those with proximities or connections in only one state (right panel) are plotted separately. Each circle denotes a neuron pair, color-coded by its proximity classification. (I) Comparison of the compound PC loadings of wiring (Figure 3B) and proximity (Figure 4D) variance. Each circle denotes a neuron pair, color-coded by its wiring classification. (J) Example neurons that show correlation between wiring-proximity changes (Left panels) and change wiring without prominent proximity changes (Right panels). IL2(L/R) neurons show correlated wiring-proximity changes. Non-dauer specific wiring partners (blue arrowheads) is replaced with dauer-specific partners when neurites prune the distal branch (blue shade) and replacing it with a new branch (red shed) that bring dauer-increased wiring partners (red arrowheads). Neurite regions that are in proximity with more non-dauer or dauer-specific neighbors are highlighted by high non-dauer neighborhood score (blue shading) and high dauer neighborhood score (red shading). Right panels, AVE neurons have a low state-specific neighborhood score (grey shading) but host connections that are increased and decreased in dauers (red and blue arrowheads).

Across dauers and non-dauers, neurons have more physical neighbors than synaptic partners (Figure 4B), which form uni-directional connection-biased networks (Figure S4A). Across individuals, physical neighbors are more conserved than wiring partnerships (Figure 4C). For neurite neighbors, the choice is thus not only whether to form synapses but also by which direction, in either state.

We identified consensus proximity differences between dauers and non-dauers (Table 4). Neuron pairs with consensus proximity relationships in either state are classified as dauer-increased or dauer-decreased if their proximity scores rank consistently and the mean score differences pass a threshold of 1 natural log unit (∼2.7-fold). Those that do not meet these criteria were classified as maintained (Methods). Between the dauer and non-dauer brain scaffold, ∼77% of physical adjacency is maintained, and remaining pairs are similarly partitioned as being increased or decreased (Figure 4E). These classifications align with their contribution to total variance by the PCA that separated the dauer and non-dauer proximity matrices along the primary axis (Figure 4D; Table 4).

However, while neuron pairs do not exhibit conflicting changes in wiring and proximity (e.g. only 0.9% of changed wiring pairs show opposite changes in proximity), there is only partial overlap between neuron pairs that change wiring or proximity (Figure 4F and 4G). Neuron pairs that maintain proximity relationship between two states host not only most maintained connections, but also 69% of wiring changes. This is recapitulated by most dauer-increased and dauer-decreased wiring pairs having low proximity loadings (Figure 4H). We observed the same trend when we applied different combinations of datasets (Figure S4D) and different thresholds for proximity differences (Figure S4E).

Thus, while dauer development activates re-organization of the brain scaffold, majority of wiring changes takes place between neurites that maintained physical contacts.

### Physical contacts are selectively activated to form and remodel wiring

Limited overlap between proximity and wiring changes led to an important question: how do proximity relationships, established by neurite neighborhood placement, affect wiring?

We first examined cases where proximity changes are correlated with wiring changes, specifically, whether these changes spatially align. If a neuron changes its neighborhoods in order to alter its wiring partners, these sites should host correlated connectivity changes.

To locate neighborhood changes in the scaffold, each point along every neurite is assigned a dauer neighborhood or non-dauer neighborhood score. A dauer neighborhood score is the portion of neighbor points from cells with dauer-increased proximity; a non-dauer neighborhood score is the portion of points from cells with dauer-decreased proximity. Neurite regions with more dauer-state neighbors are thus highlighted by high dauer scores, whereas regions with more non-dauer-state neighbors highlighted by high non-dauer scores (Figure 4I; Figure S5). Indeed, proximity-correlated wiring differences resided at neurite regions with high dauer and non-dauer neighborhood scores (Figure 4I). These regions correspond to stereotypic morphological changes from a subset of neuron classes, in two forms: addition or pruning of neurite branches and enlargement or shrinkage of varicosities along neurites (Figure S5; Video 1). These neurons change morphologies to remodel the wiring scaffold.

However, new contacts are not always converted into connections. On the contrary, among 498 neuron pairs that show increased proximity in dauers, the majority (∼81%) do not consistently host synapses (Figure 4F). This is reminiscent to the portion of physical neighbors that do not form connections in either the dauer or non-dauer state (Figure 4B).

These findings denote synapse formation a highly selective process. Physical contact is required for but does not determine wiring: neither contact nor state-dependent contact change predicts the presence, strength, or direction of wiring (Figure 4B, F-H, I; Figure S4). By changing neurite morphology, a few neurons alter physical neighborhoods to support only a small number of dauer-related wiring changes. Most neighborhood changes do not result in synaptic changes but remain conserved because remodeled neurites carve similar paths to reach their intended synaptic partners.

### Synapse drive specifies the connectome

Physical proximity permits and constrains synapse formation but does not determine wiring partnerships. This led us to examine whether wiring differences are better described by probability of synapse formation at available physical contacts.

We define synapse drive, synapse counts normalized against proximity scores in pair-wise neurons (Figure 5A), as a parameter to compare a cell pair’s compatibility as wiring partners. Across dauers and non-dauers, synapse drive varied widely across neuron pairs (Figure 5B; Table 5). Variances in synapse drive matrices readily distinguish the dauer and non-dauer connectomes, better than proximity and similar to connectivity (Figure 5C, 5D and 5E).

**Figure 5:**
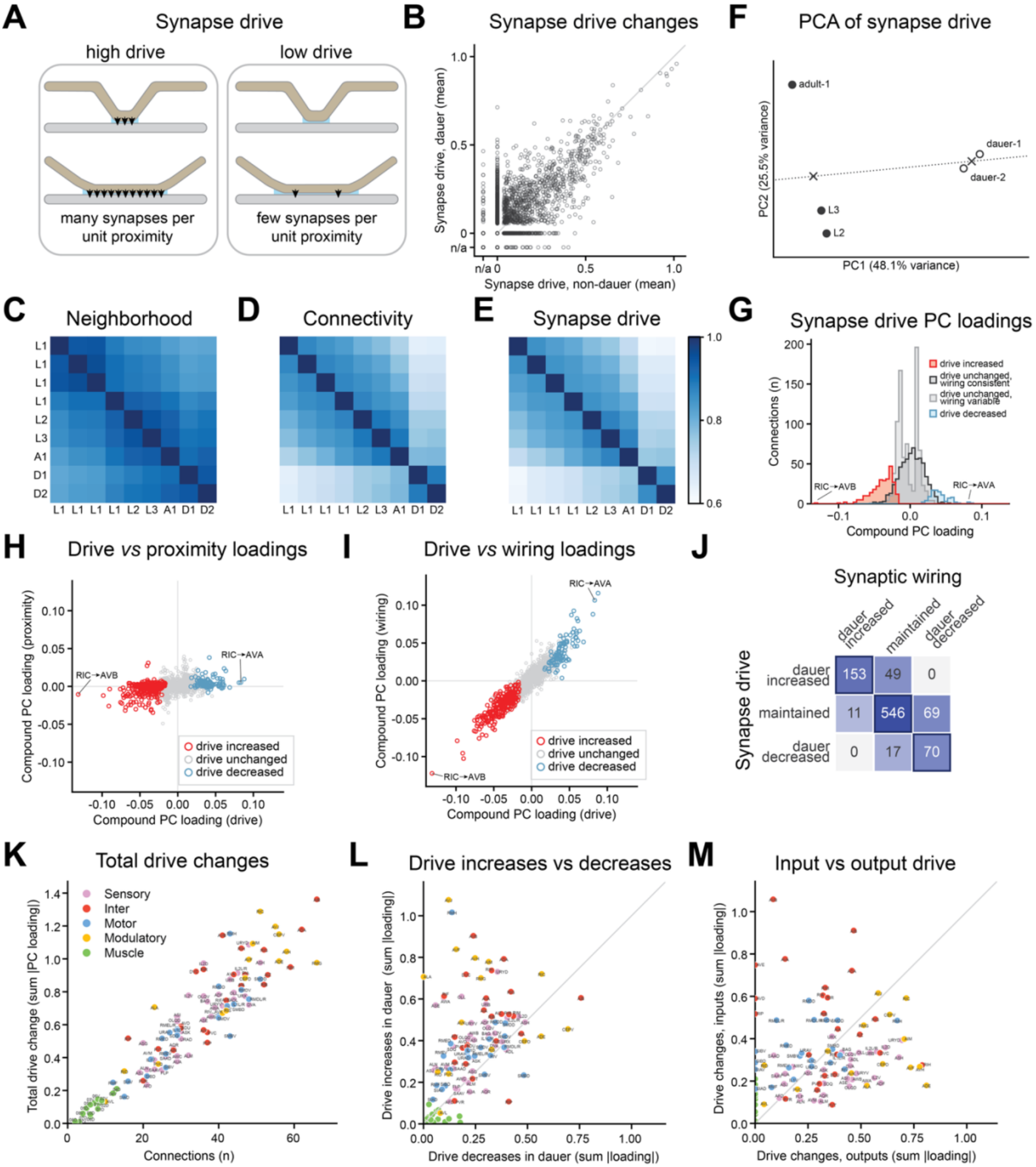
Synaptic drive between physical partners specifies the dauer and non-dauer connectome. (A) Synapse drive is the probability of two physical partners to form a chemical synapse. For our datasets, this was represented by the square root of synapse count over the log of proximity score (Methods). (B) Overall relationship of mean synapse drive of each neuron pair between the dauer and non-dauer state. Each circle represents a neuron pair. A zero synapse drive means no synapse despite an above threshold proximity score (10) between a neuron pair. A n/a synapse drive reflects no proximity (<10) between a neuron pair so that its synapse drive could not be assessed. (C-E) Cosine similarity matrices of the proximity score, synapse count, and synapse drive between different datasets, representing overall similarity of neurite neighborhood, connectivity, and wiring probability, by developmental states. (F) PCA loading of dauer and non-dauer synapse drive for neuron pairs where proximity is present in every animal (also see Methods and Figure S6). PC1 separated dauers from non-dauers; PC2 correlated with developmental ages. Crosses intersected with a dotted line correspond to the dauer and non-dauer centroids. (G) A histogram of the compound synapse drive PC loading for each connection classified as dauer-increased, dauer-decreased, and maintained using rank consistency and a two-fold difference threshold. (H-I) Relationship between synapse drive change and proximity change (H), or between synapse drive change and wiring change (I), by respective compound PC loadings. Each circle represents a neuron pair color-coded by its synapse drive classification. (J) Comparison between wiring and synaptic drive classification. Classifications are largely consistent, with some divergence. (K) Relationship between the sum of absolute synapse drive changes and the sum of connections by individual neuron class. Neurons deviated from the dotted line host a higher or lower degree of drive changes than those around it. (L) Summed synapse drive increase and decrease for each neuron class. Most neurons show a bias towards increased synapse drive value in the dauer state. (M) For each neuron, total synapse drive changes are separated by their origin being input or output connections.

The PCA applied to synapse drive matrices separated dauers and non-dauers along the primary axis (Figure 5F; Figure S6A), allowing us to rank each neuron pair by its contribution to the total variance between states (Table 5). In parallel, we applied rank tests and a 2-fold difference threshold to sort synapse drive changes in the dauer state (Figure 5G; Figure S6B). The remaining, unchanged pairs fell into two groups: one is wiring consistent, where cell pairs form comparable number of synapses over comparable proximity in dauers and non-dauers; the other is wiring variable, which likely reflects the probabilistic nature of synapse formation. Most pairs in the variable group form synapses in only one of the animals (Tables 3 and 5).

Consistent with a minor contribution of neighborhood changes to wiring changes, state-dependent synapse drive and proximity differences are only weakly correlated (Figure 5H; Figure S6C). While synapse drive differences and wiring differences are strongly correlated (Figure 5I; Figure S6D), some neuron pairs are classified differently by wiring or synapse drive changes (Figure 5I and 5J; Figure S7; Table 6). These are explained by maintained and changed synapse drives acting on prominent proximity changes (Figure 5J). For example, 49 neuron pairs have maintained wiring despite decreased proximity. Strengths of these connections are thus preserved by increased synapse drive (Figure 5J). Synapse drive represents a robust parameter for wiring reorganization.

To evaluate how individual neurons contribute to wiring changes, we first examined their summed absolute synapse drive change. Consistent with wiring changes being broadly distributed, the more connections that a neuron has, the more likely that it contributes to the overall synapse drive change (Figure 5K). Some neurons deviate from this trend. They are biased towards increasing synapse drive in the dauer state, implicating more prominent contribution (Figure 5L; Figure S6E; Figure S6F). This is consistent with the dauer neural network hosting a similar number of connections to adults, on a much smaller scaffold (Figure 2F, G and J), and may underlie its broadened distribution of connections to neurons (Figure 2L)

When sorting each neuron by how much synapse drive changes it receives (input connection) and sends (output connections), premotor interneurons for the ventral cord motor neurons emerge as prominent contributors to input connections (Figure 5M). Hosting changes for input connections is expected: these neurons, functioning as the descending command neurons for body locomotory circuits, are predominately postsynaptic in the brain. Their prominence in receiving synapse drive changes as a group, however, might bear biological significance: descending control of motor activity may be targeted to underlie dauer-state behavioral changes.

Partner-specific synapse drive, which depends on compatibility of proximity partners, is a better descriptor of the developmental state. Neuron pairs that host greater synapse drive changes might be prioritized for exploration of functional consequence in dauer and non-dauer states.

### Synapse drive changes contribute to state-dependent behavioral differences

If a synapse drive change bears physiological relevance, it should contribute to not only structural but also functional rewiring of the circuitry. We chose a pair of most prominent synapse drive changes to investigate their functional consequence.

RIC is an octopaminergic interneuron that responds to the absence of food^33–35^ and promotes avoidance of hostile environments^36^. Its proposed structural and functional connections include short-ranged chemical synapses, longer range humoral signaling, and gap junctions^13,14,33^.

Our non-dauer connectomes share a high synapse drive from RIC to AVA, a premotor interneuron whose potentiation promotes phasic activation of backward motor state but a zero drive from RIC to AVB, a premotor interneuron that activates forward locomotion, despite similar physical proximity (Figure 6A; Figure S8A). Consistently, in non-dauers, optogenetic activation of RIC induced sustained reversals, a response that required AVA but not AVB (Figure 6B to 6C). This implicates an excitatory RIC to AVA connectivity (Figure 6E, consistent with RIC’s reported role in promoting avoidance, a reversal initiated turning away behavior, from harmful stimuli^36^.

**Figure 6:**
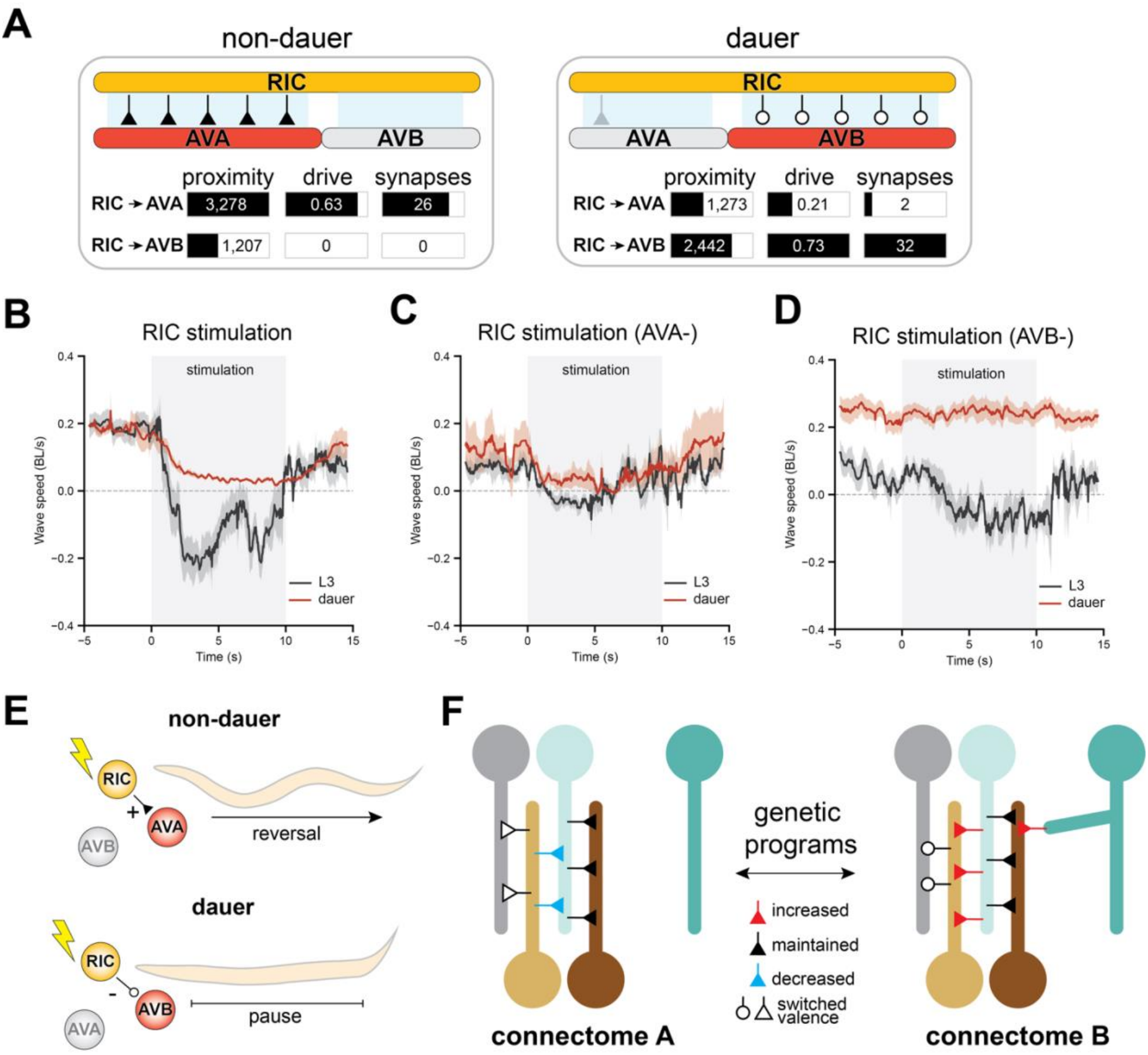
Developmental programs underlie structural and functional wiring changes in living animals. (A) A schematic summary of vEM reconstruction showed that RIC maintains physical proximity with both AVA and AVB but switches wiring partners between dauers and non-dauers. In non-dauers, RIC makes synapses to premotor interneuron AVA and no synapses to another premotor interneuron AVB. In dauers, RIC makes synapses to AVB and eliminates synapses to AVA. (B-D) Behavioral consequences of optogenetic activation of RIC. Locomotion was quantified by the direction and speed of bending wave. Negative values denote bending propagated from tail to head, hence reversal. (B) RIC activation led to sustained backward locomotion in non-dauers and pause in dauers. (C) After the anatomic removal of AVA, non-dauer’s reversal response to RIC activation was eliminated. (D) After anatomic removal of AVB, the dauer’s pausing response to RIC activation was eliminated. (E) A summary of experimental results that show post-synaptic partner and functional sign of RIC’s output between the dauer and non-dauer state. (F) Alternative developmental programs specify different connectome states by changing the molecular drive for synapse formation between select neuron pairs. A proxy of this can be read out of connectomes as the density of synapses formed on available pairwise contacts (synapse drive).

Dauers stay in paused motor state until stimulated, in contrast to non-dauer’s constitutive searching behavior^11,37^. Our dauer connectomes shared a high synapse drive from RIC to AVB and a near zero synapse drive from RIC to AVA, despite maintained physical proximity (Figure 6A; Figure S8A). Optogenetic activation of RIC induced a complete pause of forward movement, arresting dauers in its signature rod-like body posture (Figure 6B). This response required AVB but not AVA (Figure 6D). This implicates an inhibitory connection from RIC to AVB, and its role in maintaining dauers in the paused motor state (Figure 6E).

AVA and AVB’s calcium responses to opsin-mediated RIC activation, carried out in immobilized animals, supports this interpretation. In non-dauers, without the ATR cofactor required for opsin activation, neither AVA nor AVB show calcium responses to illumination required for calcium imaging (Figure S8B). Under the same imaging conditions, dauers showed calcium rise in AVB and calcium decrease in AVA (Figure S8C), consistent with dauer’s sensitization to illumination and near exclusive forward movement responses to stimuli.

In dauers, RIC activation abolished all calcium rise in AVB (Figure S8E). This is consistent with the dauer state acquiring an inhibitory connection from RIC to AVB. In non-dauers, RIC activation led to a delayed calcium rise in AVB (Figure S8D). AVA’s response, known to be obscured by immobilization, was less conclusive, but none-the-less consistent with behavioral observation. In non-dauers, AVA exhibited variable responses to RIC activation (commonly observed in immobilized animals) but trended towards calcium increase (Figure S8F), whereas in dauers, RIC stimulation did not have an effect on AVA calcium responses (Figure S8G).

The results from these experiments validate the use of synapse drive to guide functional examination of a rewired neural network (Figure 6A, 6E). Switching both the partner and valence of RIC’s output connection further highlights the necessity to incorporate molecular changes of wiring remodeling.

## Discussion

To what extent does an animal adapt the development of its wiring to the environment? We address this question by comparing *C. elegans* larvae developed in resource-rich and resource-limited environments leading to non-dauers and dauers, respectively. Dauers and non-dauers generate distinct mature connectomes, driven by alternate developmental programs.

How does a single genome generate more than one connectome? Two developmental programs encode two sets of synapse drive, the molecular affinity that defines the strength and valence of synapses between neuron pairs. Differences in synapse drive, specified by environment-informed genetic programs, underlie consensus wiring differences between two connectome states.

### Dauer reside at a mature but distinct developmental state

The dauer decision is often described as an entry to developmental arrest. This description is only appropriate for physical size and the reproductive system, not overall development. The decision to enter the dauer trajectory is made in late L1, during a period of post-embryonic neurogenesis, motor circuit reconstruction, brain wiring expansion and postembryonic neurite integration^14,17,22,24,38^. If dauer entry were a simple pause, its nervous system would arrest in an immature state. Our EM reconstructions show instead that dauers have completed all aspects of neurodevelopment except the reproductive circuitry. Non-neuronal development in the *daf-2* dauer dataset showed the same pattern (not shown). This alternative developmental strategy is sensible: dauers need a mature system to survive and disperse from an environment that does not support reproduction^29,31,39^.

### Developmental strategies to build two distinct forms of connectomes

Development of the *C. elegans* connectome does not follow a single trajectory.

Non-dauer development follows distinct processes for brain and body motor circuit maturation. At hatching, the brain already has a near mature wiring scaffold and most of the connections in adults. As the larva matures, its grows and accumulates synapses while preserving overall physical and core wiring organization. Conversely, its motor circuit is immature at hatching. The adult-form is built during the first two larval stages, as post-embryonically born motor neurons disassemble a half-circuit carried by embryonically born motor neurons at hatching and form a full circuit.

Dauer development shows both preservation and deviation from these processes. A dauer-bound larva completes assembly of the adult-form motor circuit similar to non-dauers. For the brain, while it also completes wiring, some wiring partnerships are altered to form a state that is distinct from non-dauers.

Dauers are similarly constrained by synapse counts that its larva-sized scaffold can host. To build a differentially and densely connected network, dauers employ multiple developmental strategies. A small number of neurons change neurite morphology, re-organizing part of wiring scaffold. Unchanged and altered neurite neighbors re-establish the propensity to build synapses so that some non-dauer connections are weakened or pruned and dauer connections strengthened or added.

Biasing more neurons towards increased synapse drive, more connections are added than removed. It is reasonable to speculate that the dauer connectome’s wiring expansion is functional: dauers need to alter and expand behavioral repertoires to survive or escape hostile environments.

### How to compare connectomes

Multiple datasets are required to compare connectomes. A recent study compared the nerve ring chemical wiring of a dauer with non-dauers^40^. However, with approximately 40% inter-individual variability in connectivity among isogenic individuals, comparison made by a single connectome does not allow isolation of developmental-state related changes.

Our non-dauer datasets span the developmental interval from newborn to adults, including stages when the larva chooses its developmental path. Our multiple dauer datasets reconstructed the dauer state generated by environmental or genetic induction. This enabled us to separate stereotypic wiring differences between developmental states and inter-individual variability. Principal component analyses of wiring, proximity, and synapse drive supported this separation. In all cases, one axis captured developmental progression among non-dauers, whereas another separated by the dauer and non-dauer state.

We learned two critical parameters for a robust sorting of wiring differences.

Wiring may be compared between individual cells or between cell classes. We found that compression into cell classes offers cleaner comparison because wiring asymmetry is a key component of inter-individual variability in both developmental states. We used a version of class compression that further split a few canonically defined single neuron class based on distinctions for some members’ neighborhood and wiring partnership.

Connectomes may be compared by synapse count or synapse density over available membrane contact. With a method to normalize physical adjacency across datasets, we showed that synapse density becomes a better parameter to distinguish connectomes by developmental state.

The same strategy should allow comparison of connectomes by many axes: age, sex, physiological state, genotype, or specie. Establishing individual axis-defined consensus wiring pairs, from multiple individuals and by synapse count or density support separation of salient differences from individual variability. Functional consequences provide ultimate validation of identified wiring differences.

### One genome, multiple connectome states

Plasticity in neurodevelopment is widely recognized^41–46^. The plasticity described here is governed by alternative developmental programs, genetically encoded and selectively activated upon a juvenile larva’s evaluation of its environment. Each program produces distinct wiring, which we term a connectome state. Instead of viewing an animal’s connectome as a fixed ensemble of wiring pairs, a genome can produce many connectome states, analogous to a single genome generating distinct cell types and cell states through different transcriptional programs^47^.

The signaling pathways that gate these developmental paths allow us to explore mechanistic understanding of wiring decisions. Synapse drive changes are unevenly distributed to neurons and neuron pairs between the dauer and non-dauer state. Reduced insulin signaling, through either sensing of environmental conditions or genetic manipulation, leads to activation of the DAF-16/FOXO transcription factor in all somatic cells^48,49^. This ubiquitously expressed transcriptional pathway must interact with other regulators to activate changes in a cell-type specific manner to re-program molecular compatibility between neuron pairs to remodel the connectome.

Dauer and non-dauer are not the only connectome states in *C. elegans*. Hermaphroditic dauer and non-dauer connectome states are distinguished by the same repertoire of neurons making different choices of wiring partners. Males and hermaphrodites have shared and distinct neurons^16,39,50–52^. The existing male connectome is a single composite reconstruction^16^. To understand sexual dimorphism of the connectome, we need quality reconstructions from multiple male individuals.

### From structure to function

A structural wiring diagram by itself does not predict the nervous system’s functional output^53,54^. Bridging a structural map (wiring partnerships) and a functional map (activity patterns) requires molecular information that underlies the physiological properties of neurons and their connections.

Dauers exhibit distinct behaviors from non-dauers^11,18,37,55^. We show that structural wiring changes contribute to behavioral changes in dauers, but describe only one aspect of network change. How prevalent sign changes is hard to predict, but many neurons already exhibit expression of both excitatory and inhibitory receptors for a given neurotransmitter in non-dauer state^56^. A range of molecular changes and general increase of dense core vesicles have been observed for the dauer state^57–62^, all of which would impact signaling that underlies behavioral changes.

State-dependent wiring changes involve many neurons. Behavioral changes are likely encoded by the connectome in a distributed fashion. Mapping wiring differences offer a starting point to search for most critical structural bases for behavioral changes.

Dauers exhibit bimodal locomotion, remaining in a paused state until stimulated, in contrast to non-dauer’s constitutive food searching behavior. RIC’s switch from activation of a premotor interneuron that promotes continuous motility^63^, to inhibition of a premotor interneuron that drives forward movement should contribute to the motor change.

Similarly, dauers activate nictation, a motor behavior that assists dispersal to new environment^11,64–66^. IL2 sensory neuron, required to activate nictation^18^, extensively remodels dendritic morphology and wiring partners in dauers^67–70^. Perturbation experiments revealed the critical role of one wiring partner change^40^. Gap junction coupling within the nociceptive circuitry may further contribute to altered avoidance behaviors^71^.

### Synapse drive determines wiring

Physical proximity provides opportunities for but does not specify the presence, strength or direction of wiring. Because the *C. elegans* nerve ring is compact and neurites, often from functionally related neurons, run in tightly bundled neighborhoods^13–15,72,73^, physical proximity and synaptic connectivity is globally correlated^14,74^. However, in both dauers and non-dauers, relationship between proximity and synapse formation varies widely by individual neuron pairs: some pairs with large degrees of proximity do not form synapses; others with minimal proximity consistently form synapses. Remodelled proximity and wiring between the dauer and non-dauer state show similar disparity: only a small fraction of new neighbors becomes wiring partners.

Wiring is thus made possible by establishment of neighborhoods that provide a menu of available physical partners. Similarly, some wiring changes are only possible because of changed menu of available partners. However, only a small fraction of available physical neighbors are selected to become wiring partners.

We propose that embryonic neurite outgrowth establishes robust and stereotyped neurite neighborhoods. On this scaffold, synapse drive, the result of molecular specification and part of the neuronal identity, ensures that connections are made with appropriate partners, strengths, and polarity. Indeed, transcriptional signatures have been correlated with the conversion of contacts to synapses^75,76^, and a pair of *C. elegans* neurons with shared lineage and function showed similar connectivity despite of residing at spatially different neighborhoods^73^.

Combination of a stereotyped scaffold that defines the menu of possible connections and a library of partner-specific synaptic drives that enables robust connectivity specifies a connectome (Figure 6F). This strategy is robust to developmental noise and tunable across physiological states and evolution. This is consistent with the chemoaffinity hypothesis of wiring^22^.

## Methods

### Strains and dauer induction

Wild-type dauer samples (dauers 1-3) were generated from the N2 Bristol strain^64,77^, frozen in aliquots in 2001, with a fresh aliquot thawed each year to minimize genetic drift, as in our previous non-dauer EM analyses^14,22^. Dauer 4 (*daf-2(lf)*) was genetically induced with a temperature sensitive partial loss-of-function allele of the insulin receptor, *daf-2(e1370)*^20^. OH15263^27^ was used for identifying neurons. ZM11479, ZM11467 and ZM11481 were generated in this study, and used for behavioral experiments. ZM11811 was generated in this study and used for calcium imaging experiments (Table 7). All strains were maintained as self-fertilizing hermaphrodites using standard Nematode Growth Medium culture plates seeded with a lawn of OP50 bacterial food^77^. N2, OH15263, ZM11467, ZM11479, ZM11481 and ZM11811 dauers were induced by limited amount of food available to an overcrowding population in liquid culture at 25°C and confirmed to be resistant to 1% SDS prior to subjecting them to EM sample preparation, behavioral imaging or calcium imaging. *daf-2(e1370)* was maintained at 15°C and dauers were induced by shifting L1 larvae to 25°C for several days^78^.

**Table 7:** Strain table. *C. elegans* strains used in this study.

| **Strain name** | **Genotype** | **Used for** | **Comments** |
|---|---|---|---|
| N2 | wildtype | non-dauers and dauers 1-3 | EM datasets |
| CB1370 | *daf-2(e1370)* | Dauer 4 | EM dataset |
| OH15263 | *otIs670* | Neuron counts | Neuropal (Yemini et al., 2023) |
| ZM11467 | *hpEx4553[Ptbh-1-Chrimson::RFP; Pttx-3-GFP]* | Behavior | RIC Chrimson |
| ZM11479 | *hpIs321[Pnmr-1s-Tomm20::miniSOG-SL2-RFP];<br>hpEx4553[Ptbh-1-Chrimson::RFP; Pttx-3-GFP]* | Behavior | AVA minisog (Kawano et al., 2011);<br>RIC Chrimson |
| ZM11481 | *hpIs331[Plgc55m-Tomm20::miniSOG-SL2-RFP];<br>hpEx4553[Ptbh-1-Chrimson::RFP; Pttx-3-GFP]* | Behavior | AVB minisog (Kawano et al., 2011);<br>RIC Chrimson |
| ZM11811 | *hpIs819[Ptwk-40s-GCaMP6::T2A::NLS::RFP];<br>hpEx4553[Ptbh-1-Chrimson::RFP; Pttx-3-GFP ]* | Calcium imaging | AVA and AVB GCaMP;<br>RIC Chrimson |

### Electron microscopy analyses: sample preparation and imaging

Wild-type dauer 1 and dauer 2 were high-pressure frozen using Leica EM ICE. Freeze substitution was carried out as follows: 1) -90°C for 90 hours in 0.5% glutaraldehyde and 0.1% tannic acid in anhydrous acetone; 2) a linear temperature rise from -90°C to -60°C over 20 hours; 3) at -60°C, anhydrous acetone wash over 3 hours followed by replacement of 2% osmium tetroxide in anhydrous acetone; 4) a linear rise from -60°C to -20°C over 8 hours; 5) hold at -20°C for 11 hours; 6) a linear rise from -20°C to 4°C over 2 hours; 7) hold at 4°C for 2h; 8) a gentle rock at room temperature (∼20°C) for 30 min; 9) washing with anhydrous acetone. Dauers were individually embedded with a Spurr-Quetol resin^79^. Both samples were sectioned transversely, post-stained with 2% uranyl acetate and 3% lead citrate, and imaged by serial section array tomography^80^ at 2x2x50 nm voxels on the Zeiss Gemini 2 and Zeiss Crossbeam 550 SEM using the Atlas 5 Array Tomography software. Both EM volumes span the brain neuropil (nerve ring), retrovesicular ganglion, and anterior nerve cords, and were aligned into 3D volumes using SAToRI^81^.

Wild-type dauer 3 was frozen using Leica EM HPM100. Freeze-substitution was carried out as follows: 1) -90°C for 96 hours in 0.5% glutaraldehyde and 0.1% tannic acid in anhydrous acetone; 2) at -90°C, washing with anhydrous acetone and replacing it with 2% osmium tetroxide in anhydrous acetone; 3) hold at -90°C for 28 hrs; 4) a linear rise from -90°C to -20°C over 14 hrs; 4) hold at -20°C for 16 hr; 5) a linear rise from -20°C to 4°C over 4 hrs; 6) at 4°C, washing with anhydrous acetone; 7) after warming up to room temperature, infiltrating and embedding in minimal Durcupan resin^82^. A dauer sample was mounted onto an imaging pinhead, and transverse images were collected at 5x5x8nm voxel by FIB milling on the Zeiss Crossbeam 540 using ATLAS 3D software. Images were aligned with TrakEM2^70,82,83^. It spans from the tip of nose to the end of the nerve ring neuropil.

Dauer 4, the *daf-2(e1370)* dauer was high-pressure frozen using a Balzers HPM010 at the Janelia campus. It was longitudinally sectioned and post-stained by uranyl acetate and lead citrate. The whole animal was imaged at 3.1x3.1x70nm voxels using TEM^84^ and aligned with TrakEM2^83,85^.

### Cell identification

All datasets were imported into CATMAID^86^ for skeleton reconstruction. Dauers 1-3 were also imported into VAST^87^ for volumetric segmentation. Cells were identified by stereotypical features in soma position, neurite trajectory, neurite fascicule, vesicle composition, and wiring partners. As in non-dauer datasets^14^, developmental anomalies were present for dauers. Most notable is the presence of an additional RIC neuron in dauer 1, likely caused by failed programmed cell death of its sister cell after final division^10^.

### Definition of the brain and the locomotory module

The *C. elegans* brain, also called the nerve ring, consists the neuropil between the anterior and the posterior pharyngeal bulb and the neuropil anterior to ventral sub-lateral commissures. Comparable brain regions across dauer and non-dauer datasets were defined as before^14^, illustrated in Figure S1. Briefly, stereotypic landmarks are used to mark the anterior-dorsal, posterior-dorsal, posterior-ventral, and lateral boundaries of the brain region in each EM volume. From anterior to posterior, the nerve ring starts at where the midline projection from the RIP interneuron soma intercepts the left and right dorsal labial process bundles. The dorsal region ends at the intercepts between these labial processes and the projection from ALM sensory neuron and SMDV motor neuron, above the AVA interneuron soma. The ventral posterior ends at where the left and right ventral sub-lateral cord’s commissures exit the ventral nerve cord. Lateral borders are marked by where the left-right lateral and ventral labial process bundles intercept neurites within the nerve ring. Cellular processes reside within these boundaries are each labelled for every entry and exit sites. Soma for 22 neurons reside inside the brain region because they make direct contact with processes in the nerve ring.

EM volumes of dauers 1 and 2 further include the anterior end of the body locomotory circuit, with the volumes ending at the DD1 cell body (dauer 1) or immediately anterior of it (dauer 2), respectively. All motor neurons were identified and mapped for chemical synapse connections.

### Chemical synapse annotation

Mature chemical synapses exhibit stereotypic patterns when examined across sections. They typically include swelling of a presynaptic bouton, appearance of stereotypic clear and dense core vesicles, and presynaptic dense projections, which mark the centers of active zones^79^. The presynaptic dense projection is the most obvious and unitary feature to anchor the center of a presynaptic bouton. As most post-synaptic members lack post-synaptic density, post-synaptic partners are assigned by adjacency to the presynaptic dense projection, within a 100nm radius. Many synapses at the brain are polyadic, where a single presynaptic cell partners with multiple postsynaptic cells.

Manual annotation involves identification of individual active zones, followed by assignment of post-synaptic partners to each along with a confidence score. If a synapse was annotated by three rounds of independent annotation, it was reviewed for potential inclusion into the connectome. Low confidence synapse annotations were not included in the connectome matrices but maintained in the EM volume for those who might be interested to re-review. After all synapses noted by three independent annotations were reviewed, those with the highest confidence score (5) are included into a connectome matrix. The sum of active zones between two cells is the synapse weight of a connectivity.

We performed full synapse annotation for two additional wild-type dauers (one being dauer 3) and decided that they could not be used to for quantitative comparison with the non-dauer connectomes. Both were imaged by FIB-SEM. With the absence of post-sectioning staining and with beam current limitation to reduce charging, both EM volumes had reduced signal-to-noise ratios when compared to our other datasets. This led to uncertainty and under-annotation of chemical synapses.

### Assembly of a connectome

A brain connectome refers to a weighted directed graph where nodes are neurons or neuron classes, and edge weights are active zone counts in the brain of a *C. elegans* individual. Due to symmetry in anatomy and connectivity, graph nodes can be assembled at three levels of connectivity. The first is at the level of an individual cell. The second is grouping bilaterally symmetric pairs of cells. Of 180 neurons and 32 head muscle cells, all but 10 neurons exist as a left-right pair along the midline. Cells with left-right symmetry is sorted into a single cell pair and those without is considered as a cell pair with a single member. The third is at the level of cell classes. Neurons are grouped into anatomically related classes in legacy *C. elegans* study^13^, most are left-right cell pairs, but a few consist of additional axis. For example, the RME class consists 6 individual cells that we divided into 3 sub-classes: RMED (a single member sub-class), RMEV (another single member subclass), and RMEL/RMER (two members of a bilaterally symmetric subclass). Connectome comparison can thus be made at all three levels; each reveals a different aspect of connectivity. In this study, we chose a version of class compression (Table 2) because we found it best separate inter-individual variability from asymmetry (Figure S3).

### Volumetric segmentation

Neuronal and head muscular processes inside the brain neuropil were volumetrically reconstructed for dauers 1, 2 and 3 using mEMbrain, a Convolutional Neural Network (CNN) machine learning algorithm^88^. We used a pre-trained model from an octopus vertical lobe dataset^88,89^ with at least two rounds of training with for each dauer dataset. Profiles that belong to the same process were merged by similarity prediction^89^ and verified by skeleton nodes manually generated during cell tracing and identification. This was followed by manual proof-reading and correction for membranes and merges. Glia could not be reconstructed by mEMbrain due to their thin projection. Since they do project into the nerve ring, we manually added boundaries in these areas. Segmentation and proof-reading were performed in VAST^87^. Models were rendered in Blender. We did not perform volumetric reconstruction of dauer 4 (*daf-2(e1370)* dauer) because its section thickness and alignment quality made this unfeasible.

### Mesh generation

Segmented volumes were 4x downsampled. For each neuron, a 2D surface mesh was extracted using the marching cubes algorithm. For downstream proximity comparisons, all meshes in each dataset were uniformly scaled to the size of the adult-1 nerve ring. Scaling values were estimated based on the principal component of a point cloud sampled evenly from the whole nerve ring segmentation. We verified scaling by visual examination of each dataset’s point cloud overlaid with adult-1’s point cloud. Scale factors to adult 1 were 1.54 (L2), 1.53 (L3), 1.67 (dauer 1), 1.54 (dauer 2) and 1.84 (dauer 3).

### Assembly of a proximity matrix

To calculate proximity, the surface of each mesh was evenly sampled by 1000 points. For each point, a search radius was defined, in which points from other meshes were counted. This radius is normalized for datasets of different sizes because of scaling applied to all nerve rings to bring them to approximately the same scale (see Mesh generation). For two neurons A and B, the set of neuron B points which lay within the radius of any neuron A points is considered to be in proximity of AB. The set of neuron A points within radius of neuron B points is considered to be in proximity of BA. The number of neighbor-point pairs between cell A and cell B is their proximity score; it is the same counted from either cell.

### Residual scale correction of proximity scores

After uniform scaling of the meshes, each dataset retained a small global offset in its proximity scores that was uniform across neuron classes and across the score range, and as large within a state as between states (Figure S4B). We estimated the offset of each of the six post-L1 datasets with proximity data (L2, L3, adult 1, dauers 1 to 3) by a one-step median polish of the natural-log class-level scores: for every class pair in contact (at least 10 points) in two or more datasets, the median of its log scores across those datasets served as the reference, and a dataset’s offset is the median of the differences from the reference over all its contacts, centred to a mean of zero across datasets (L2 +0.17, L3 +0.09, adult 1 +0.44, dauer 1 -0.28, dauer 2 -0.09, dauer 3 -0.33 log units; Table 4). Each score was divided by the exponential of its dataset’s offset. Because the 10-point contact threshold is a detection limit in sampling units, the presence of contact was decided on the uncorrected score, and corrected scores of pairs in contact were not allowed to fall below 10. Corrected scores were used for every comparison of proximity magnitude (classification of proximity changes, proximity PCA and loadings, synapse drive); analyses of contact presence (Figure 4B and 4C) use uncorrected scores. The effect of the correction on the classification is shown in Figure S4C.

### Definition and assembly of consensus groups

Connections were compared at the class level (Table 2) between four non-dauer (L2, L3, adult 1, adult 2) and three dauer (dauers 1, 2 and 4) connectomes, excluding self-connections and neurons absent from some datasets (PVW, PLN, HSN). A connection entered the comparison if it belonged to either consensus: present (at least one synapse) in all three dauers (699 connections) or present in both adults and in L2 or L3 (716); 974 connections in total. A connection was classified as dauer-increased when its synapse count in every dauer exceeded that in every non-dauer (a maximal Mann-Whitney U statistic), dauer-decreased for the reverse, and maintained otherwise. Fifty changed connections that fall short of strict separation were assigned by manual evaluation: those separated by the two wild-type dauers but not by the *daf-2(lf)* dauer, whose 70-nm sections made synapse annotation more difficult, and those absent from every dauer and from one of the two larvae, where the zero counts tie. Connections present in at least one post-L1 connectome but in neither consensus were classified as variable (1,423). Of the 699 connections in the dauer consensus, 194 are dauer-increased, 455 maintained and 49 dauer-decreased; of the 716 in the non-dauer consensus, 26 are dauer-increased, 544 maintained and 146 dauer-decreased (Table 3).

Class-level proximity scores, the sum over member cells, were compared after residual scale correction between three non-dauer (L2, L3, adult 1) and three dauer (dauers 1 to 3) nerve rings, with scores below 10 points treated as no contact. A class pair entered the comparison if it was in contact in all three dauers or in all three non-dauers. A pair was classified as dauer-increased when its log score in every dauer exceeded that in every non-dauer, with absent contacts entered as zero, and the mean log score differed by more than one natural-log unit (2.7-fold); dauer-decreased for the reverse; maintained when it was in contact in every dataset of at least one state without such a change; and variable otherwise (Table 4). Seven class pairs whose automated scores missed small contacts seen on EM inspection were re-assigned by hand (Table 4). The classification at thresholds of 1, 2, 2.25 and 3 log units, and with two instead of three dauers, is compared in Figure S4D and S4E.

### Dauer neighborhood score and non-dauer neighborhood score

To visualize where neighborhood changes occur on the neuron structures, we scored each sampled points used to derive the proximity matrix. Each point is associated with a pool of neighbor points with cell identity. Each neighbor point is thus classified as being ‘dauer increased’, ‘dauer decreased’, ‘maintained’ or ‘variable’, according to the consensus classification to the cell. Each point is assigned a dauer or non-dauer score by the percentage of dauer increased or dauer decreased neighbor points over total neighbor points.

### PCA and similarity matrices for connectivity and proximity

From the weighted directed graph that describes each connectome or proximity matrix, we obtained the full list of edges. A one-dimensional vector of all edge weights for each dataset, with absent edges entered as zero, was used to calculate cosine similarity between datasets and for PCA decomposition. Neurons absent from some datasets were excluded: the ten late post-embryonic classes from comparisons that include L1 datasets, and PVW, PLN and HSN from post-L1 comparisons. Edge weights were transformed before both analyses. For connectomes, our consensus classification gives weight to consistent changes in low synapse counts (for example between 1 and 0); to reflect this, the square root of each synapse count was used for the comparison of the seven post-L1 connectomes. The comparison of all eleven connectomes used untransformed counts. For proximity, contact sizes range over several orders of magnitude and the consensus classification uses a log-fold cutoff; accordingly, offset-corrected proximity scores below 10 points were set to zero and the remainder log-transformed. From the PCA, the centroids of the dauer and non-dauer datasets in the PC1-PC2 plane define the dauer-non-dauer axis; the projection of each edge’s PC1 and PC2 loadings onto this axis is its compound dauer-non-dauer loading.

### Synapse drive matrices

As both connectome and proximity matrix shared the same nodes of the weighted directed graph, operations can be directly applied to their edges. In this case, synapse drive, which is a measure of synapse density over available contact, was calculated as edge weights of the connectome divided by the edge weights of the proximity matrix. Due to the range of proximity values, small values could result in disproportionately large synapse drive values. To account for this, same adjustments for PCA were applied: square root was applied to connectome, and log transformation was applied to proximity score before taking their ratio. Drive was computed for the five datasets with both measures (L2, L3, adult 1, dauers 1 and 2) for every directed class pair in contact; pairs without contact have no drive. PCA, loadings and classification used the 1,797 connections in contact in all five datasets with at least one synapse (Table 5). A connection was classified as dauer-increased when its drive in both dauers exceeded that in every non-dauer and the mean drive differed at least two-fold, dauer-decreased for the reverse, and maintained otherwise (Figure 5G).

### Behavioral imaging

Animals were soaked in 0.3 mM ATR solution for 1hr. They were transferred to an imaging plate (no food, no peptone, with 0.1 mM ATR). Recoding commenced 1-3 minutes after the transfer. Stimulation regimen was 10s light ON followed by 30s of light OFF, repeated for 3 stimulation cycles. Worms were kept in darkness at every step except stimulation and recorded with a custom-made tracking microscope at 10x magnification.

### Quantification of body-bending wave velocity

Full body masks and 100-segement centerlines were generated using the WormLab software (MBF Bioscience). Body-bending wave velocity was quantified using a custom Python script. Centerline coordinates were spatially smoothened, and local body curvature *κ*(*s*, *t*) was calculated from the spatial derivative of the tangent angle along the body, where *s* denotes position along the body and *t* is time. Curvature time series were low-pass filtered to reduce tracking noise. To estimate wave propagation velocity, we computed the analytic signal of *κ*(*s*, *t*) at each body position using the Hilbert transform. The instantaneous phase, *ϕ*(*s*, *t*), was extracted from the analytic signal. Local wave velocity was then calculated from the temporal and spatial phase gradients:

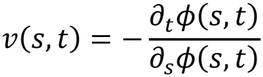

Body position was normalized by worm length, yielding velocity in body lengths per second. Wave velocity computed as above is a signed quantity, with positive values indicating propagation from head to tail, as during forward locomotion, and negative values indicating propagation from tail to head, as during backward locomotion. The spatial median of local wave velocity provided a single signed velocity estimate for each frame, which was used to summarize overall propagation speed across the body. Wave velocity traces were aligned to optogenetic stimulation onset and compared across experimental conditions.

### Calcium Imaging

Recording was carried out in semi-immobilized animals with a modified experimental setup described in previous studies ^38,63,90^. Briefly, L4-stage animals carrying a RIC-specific Chrimson transgene and a AVA/AVB calcium reporter were incubated on 0.3 mM ATR solution (ATR+) or M9 (ATR-) for 1 hour. They were transferred to a 12% agarose pads (in M9 buffer) for confocal laser stimulation and calcium imaging. The significantly higher concentration of agarose than in previous work was needed to restrict the movement of dauers. They were imaged using a Nikon Ti2 spinning disk confocal microscope equipped with an Andor Zyla VSC-07720 sCMOS camera. Imaging was performed using a 20x objective lens (NA 0.75) with a 1.50x optical zoom. Animals were subjected to 488 nm (24% power) and 561 nm (48% power) laser excitation for simultaneous AVA and AVB calcium imaging and RIC activation. Each animal was subjected to at least 3 epochs of light stimulation, each recorded at 20fps (200 frames, at 50 ms exposure time) for a total duration of 10s, separated by at least 30 seconds. To process calcium signals, each epoch was individually aligned to the first laser-on frame. The AVA and AVB soma mask were tracked with SAM3 and visually verified, and the smallest mask size (Pmin) was applied to each frame to extract the brightest fluorescence signals. Raw signals denote of the mean of Pmin pixels. Signal changes were normalized against the initial fluorescent intensity (ΔF/F0).

## Tables

*(Table in supplemental files)*

**Table 2: Classification of neurons and head muscle cells into classes.** Neurons were compressed into symmetric classes to reduce the impact of asymmetry and focus on inter-individual variability. Most are consistent with canonical classes^13^ but some are further divided because of divergent connectivity. Head muscle cells are part of the brain system because of their role in head steering and active sensing. They are divided into multiple classes with left-right symmetry based on the muscle arm process’s neighborhoods and motor neuron partners^22^.

*(Table in supplemental files)*

**Table 3: Chemical synapses between neuron classes.** The number of synapses from each presynaptic class to each postsynaptic class in all eleven connectomes, and the contribution of each connection to the principal components that separate the connectomes (Figure 3E to 3G). Connections found in the post-L1 connectomes are classified as dauer-increased, maintained, dauer-decreased; variable refers to non-consensus connections (Figure 3D). Connections that were classified manually are marked.

*(Table in supplemental files)*

**Table 4: Physical proximity between neurite pairs.** The proximity score of each pair of classes in all ten nerve rings, and the scores of the six post-L1 nerve rings after correction for differences in overall scale between animals (Figure S4B). Pairs in contact in the post-L1 nerve rings are classified as dauer-increased, maintained, dauer-decreased or variable, with their contribution to the principal components of Figure 4H and 4I. The last sheet sets the proximity classification of each pair beside its wiring classification, as compared in Figure 4G and Figure S4D.

*(Table in supplemental files)*

**Table 5: Synapse drive of dauer and non-dauer nerve rings.** Synapse drive is the square root of the synapse count divided by the natural log of the proximity score. The table gives the drive of each connection in the five datasets that have both synapse and proximity data (L2, L3, adult 1, dauer 1 and dauer 2), its classification as dauer-increased, maintained or dauer-decreased, and its contribution to the principal components of Figure 5F and 5G. A second sheet sets the drive class of each connection beside its wiring class, as compared in Figure 5J, and gives the reason where the two differ.

*(Table in supplemental files)*

**Table 6: Changes in physical proximity, connectivity and synapse drive in dauers.** For every pair of classes that touches or forms a synapse in a post-L1 dataset, the table lists its proximity class (Table 4), its connectivity class (Table 3) and its synapse drive class (Table 5) side by side, as drawn in Figure S7, together with the mean proximity score, synapse count and drive in non-dauers and in dauers.

## Videos

**Video 1: Morphology and wiring of neuron classes in non-dauers and dauers.** Neurite shading indicates dauer-related or non-dauer neighborhood scores. A dauer neighborhood score is the portion of neighbor points from cells with dauer-increased proximity; a non-dauer neighborhood score is the portion of points from cells with dauer-decreased proximity. Neurite regions with more dauer-state neighbors are thus highlighted by high dauer scores, whereas regions with more non-dauer-state neighbors highlighted by high non-dauer scores. Arrowheads represent wiring.

## Acknowledgements

We thank Leila Pezeshki, Shifei Wu, Chi-Yip Ho, Li Yi, Fuming Yang, Jason Yang, Oliver Tang, Zenan Tang, Dylan Fong, Mei Sun, Yalin Wang, Stephan Saalfeld and Ali Darbandi for their contribution to EM sample preparation, EM annotation, segmentation and server maintenance, and Eugene Myers for supporting the acquisition of dauer 4. We thank Yan Li and Wesley Hung for transgenic strains. We thank the Hobert lab for generating OH15263 and making it available at the *CGC*. We thank Aravinthan Samuel for reading through many versions of this manuscript. We are grateful for funding from the CIHR, CFI, NIH Brain Initiative and HHMI Janelia to support this project. Some strains were provided by the CGC, which is funded by NIH Office of Research Infrastructure Programs (P40 OD010440). C.C. and G.S. were supported by grants from the National Natural Science Foundation of China (T2293720, T2293721, 32171006) and the International Partnership Program of Chinese Academy of Sciences (080GJHZ2022036FN).

## Author contribution

*Conception*: Mei Zhen; *EM samples*: Mei Zhen, Ben Mulcahy, Mona Wang, Sebastian Britz, Sebastian Markert; *EM dataset acquisition*: Ben Mulcahy, Ishaan Singh Chandok, Sebastian Britz, Christian Stigloher, Anna Steyer, Yannick Schwab, Stephan Preibisch; *EM dataset annotation*: Mona Wang, William Li, Daniel Witvliet, Ben Mulcahy; *EM segmentation*: Mona Wang, Yaron Meirovitch, Daniel Berger, Mei Zhen, Ben Mulcahy; *Visualization*: Mona Wang, Daniel Berger, William Li, Ben Mulcahy; *EM dataset analyses*: William Li, Ben Mulcahy, Mona Wang, Chang Chang, Mei Zhen, Guangwei Si; *LM dataset acquisition and analyses*: William Li, Hongruo Zhang, Tosif Ahamed, Ben Mulcahy, Mei Zhen; *Manuscript preparation*: Mei Zhen, Ben Mulcahy, William Li, Mona Wang; *Supervision*: Mei Zhen, Ben Mulcahy, Guangwei Si; *Funding*: Mei Zhen, Jeff Lichtman.

## Supplemental information

**Figure S1:**
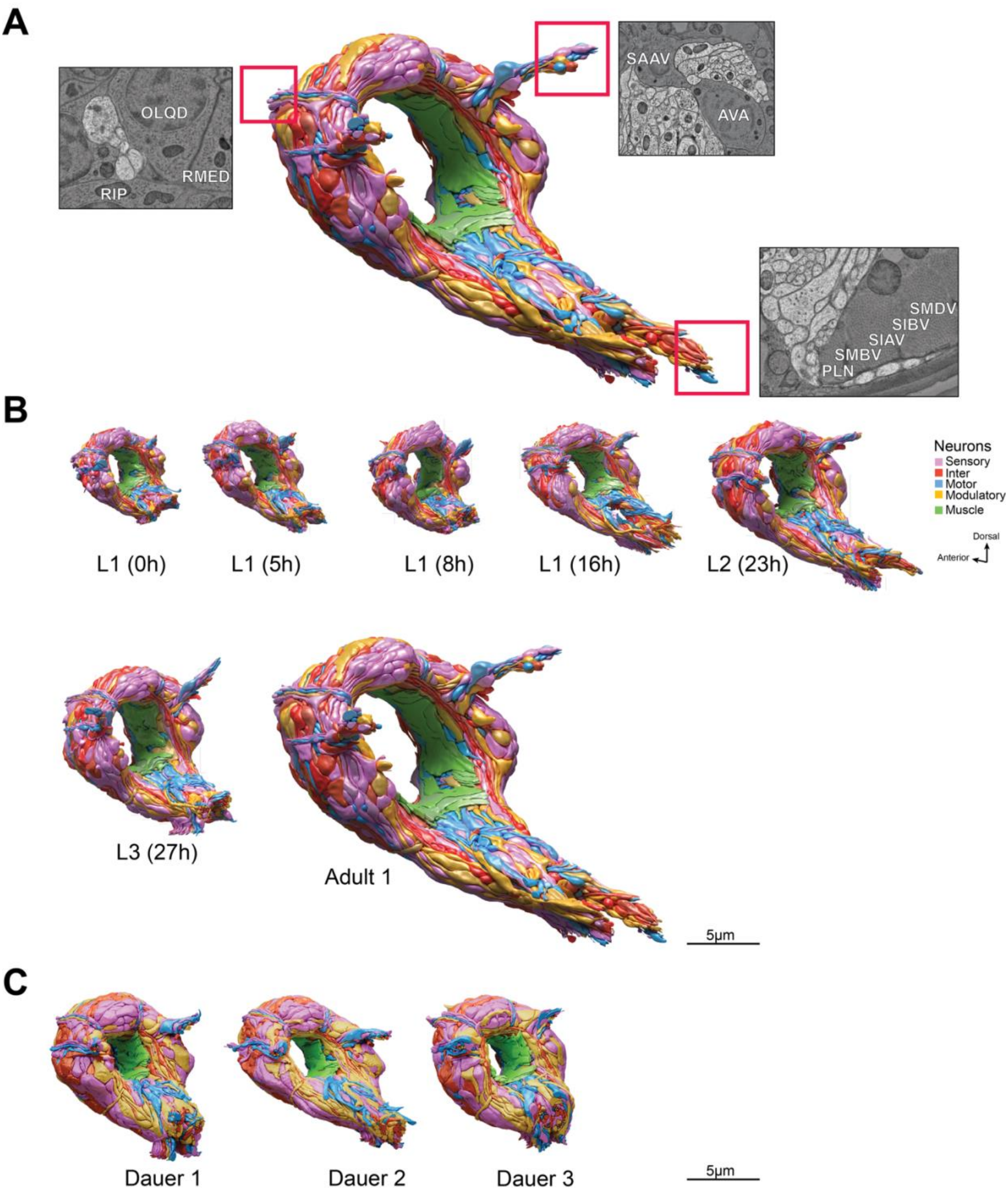
Landmarks to compare the brain volumes of dauers and non-dauers. (A) Stereotypic landmarks were used to determine the boundaries of the nerve ring volume. EM images illustrate landmarks that define the anterior (panel on the left), lateral (upper panel on the right) and posterior (lower panel on the right) boundaries, including specific neuronal cell bodies and the exit/entry sites of the sublateral motor neuron processes, named in respective EM images. (B) Volumetric reconstruction of non-dauer brains from Witvliet et al., 2021^14^. Numbers in brackets denote corresponding developmental time after hatching (0hr) at 25C. (C) Volumetric reconstruction of dauer brains generated in this study.

**Figure S2:**
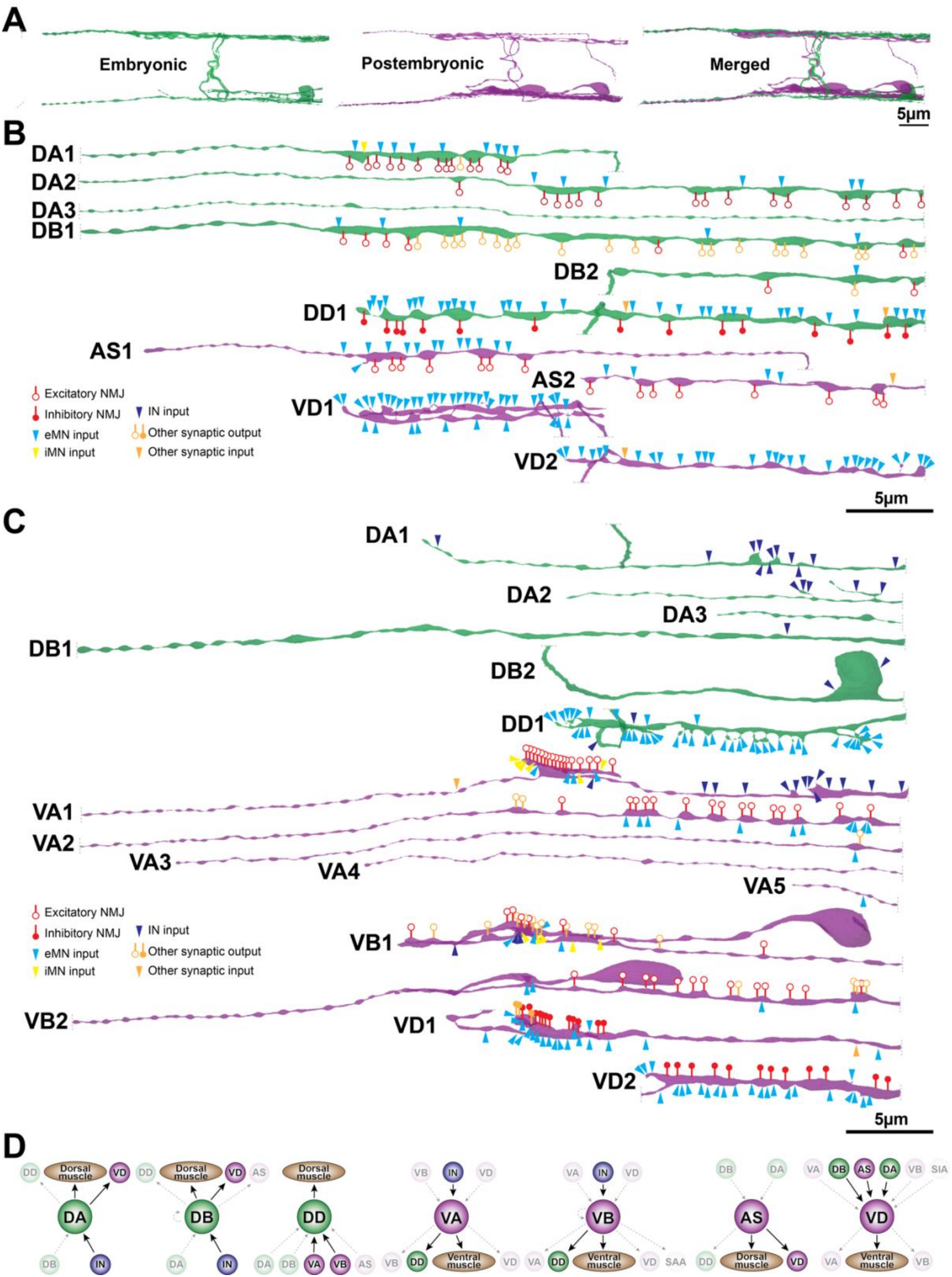
The dauer locomotory circuitry exhibits adult-form wiring. (A) Volumetric reconstruction of the anterior part of the body motor circuit from the dauer 1 EM volume, highlighting the embryonic (green) and postembryonic (magenta) motor neurons. (B) Volumetric reconstruction of processes of all anterior motor neurons that run along the dorsal nerve cord and their connectivity. Color codes denote whether each is born embryonically (green) or post-embryonically (magenta). Arrowheads and stem loops denote input and output chemical synapses, color-coded for cell type and valence of connections. These processes run as a tight fascicle, but were shown as a staggered top-to-bottom set of individual neurites for clarity. (C) Volumetric reconstruction of ventral processes of anterior motor neurons and their connectivity. They run as part of a tight fascicle along the ventral nerve cord, but are separately displayed as a staggered top-to-bottom set for clarity. (D) Connectivity diagrams of each motor neuron class in the dauer state. Because of the compact nature of the neuromuscular zone, some of the anatomically defined postsynaptic connections may not reflect functional synaptic connections. Alternatively, these connections may play modulatory or minor roles in motor circuit activity. These lower confidence connections are shown but greyed out.

**Figure S3:**
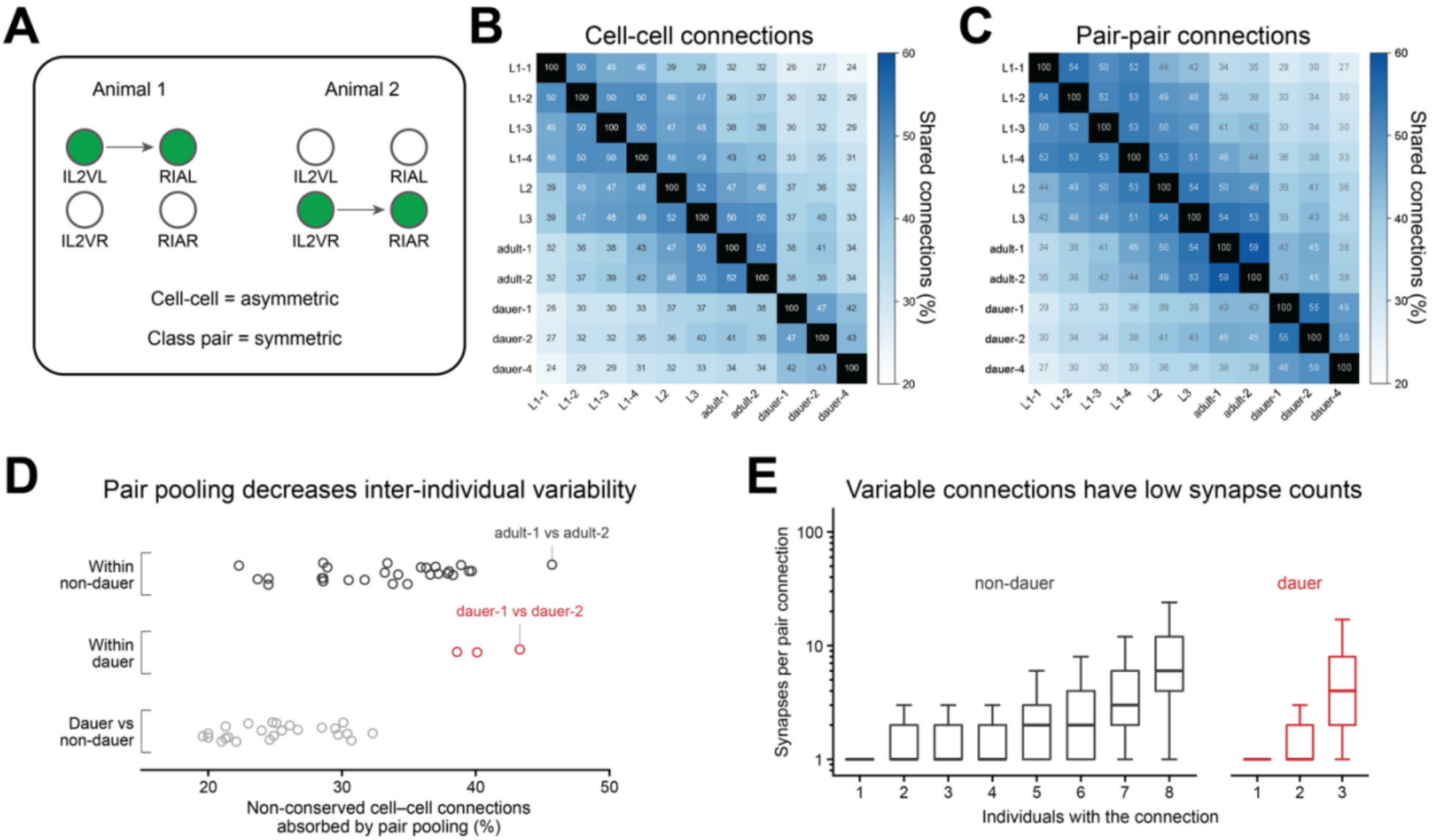
Asymmetry and weak connections contribute a large fraction of inter-individual variability. (A) *C. elegans* neurons are grouped into classes, most as a left-right pair; a few classes have one neuron. In this example of two animals, IL2 to RIA connection has wiring differences at the cell-to-cell level, but not at the class level. (B and C) The percentage of shared connections at the cell-to-cell (B), and pair-to-pair (C) levels across the non-dauer and dauer datasets. Pair connections are an intermediate between cell and legacy class, which further split some legacy classes into sub-class (Table 2). For example, we split the 6 neuron-member legacy IL2 class is split into three sub-classes, the IL2V class (IL2VL/R), IL2D class (IL2DL/R), and IL2 class (IL2L/IL2R). Pooling led to increased connection similarity by reducing wiring asymmetry between class members. (D) Symmetric pair pooling decreases apparent inter-individual variability. The percentage of non-conserved cell-cell connections is decreased within non-dauers, within dauers and between dauers and non-dauers. The non-dauer distribution is wide, likely reflecting differences between developmental stages, while the adult 1 and adult 2 comparison shows a higher percentage of non-conserved cell-cell connections absorbed by pooling. Similarly, the dauer versus dauer comparisons show a high percentage of connections absorbed. Dauer versus non-dauer comparisons are left shifted, reflecting true differences between dauer and non-dauer datasets. (E) Connections seen in smaller numbers of datasets tended to have lower synapse counts in both dauers and non-dauers.

**Figure S4:**
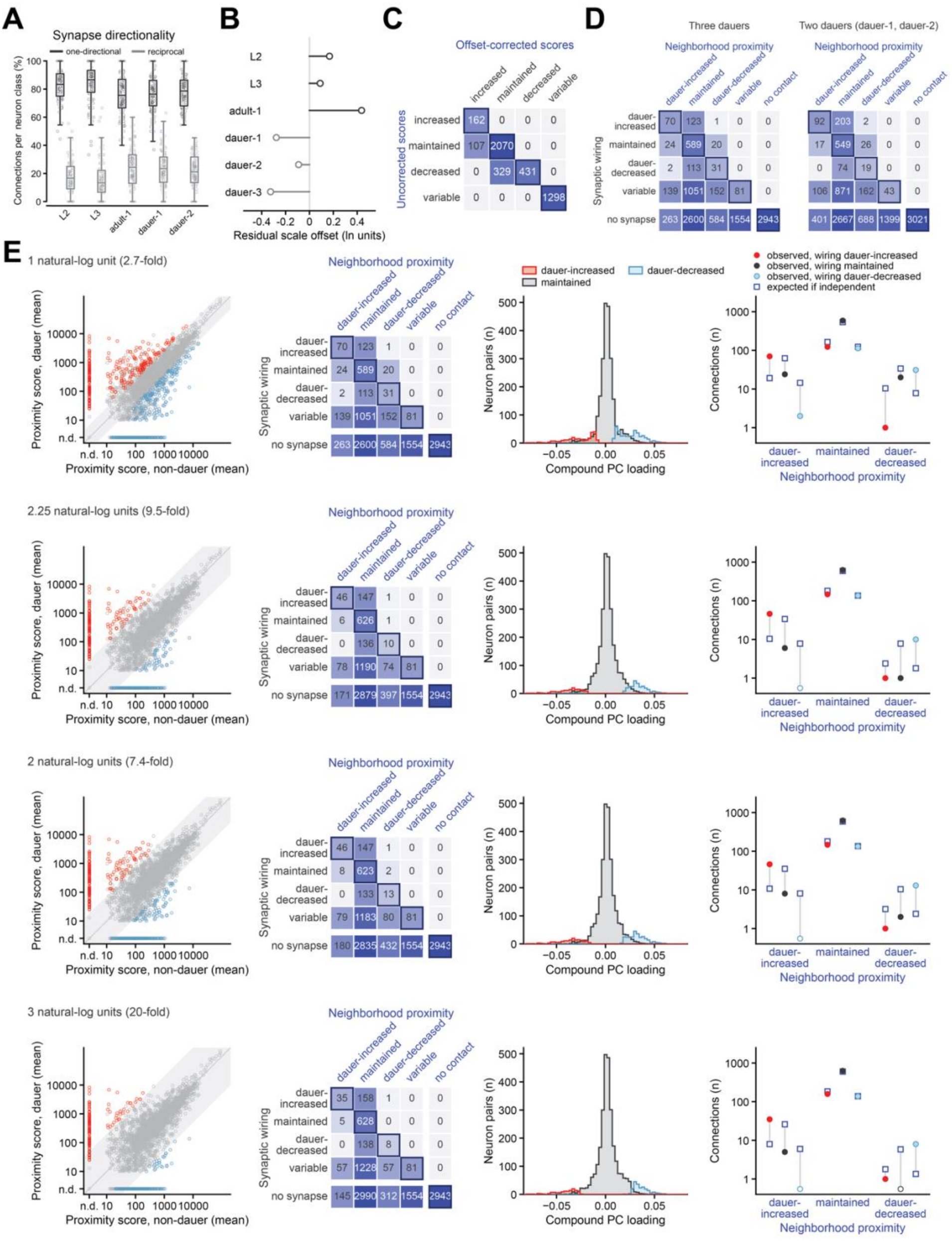
Synapse directionality and data handling for proximity change classification. (A) The directionality of wiring connections in the post-L1 datasets. (B) Residual per-animal scale offsets. For every class pair in contact (≥ 10 proximity points) in two or more of the six post-L1 nerve rings with proximity data, each animal’s log proximity score was compared with the median across the animals sharing that contact. The median difference over all of an animal’s shared contacts is its residual scale offset after uniform scaling, centred on zero across animals (black, non-dauers; grey, dauers). Non-dauers scored systematically higher (L2 +0.17, L3 +0.09, adult 1 +0.44 natural-log units) and dauers lower (dauer 1 -0.28, dauer 2 -0.09, dauer 3 -0.33). These offsets were removed from the proximity scores before all proximity analyses (Methods). (C) Effect of the offset correction on the classification. Each class pair with a proximity score (n = 4,397) was classified at the 1 natural-log unit threshold on the uncorrected (rows) and on the corrected (columns) scores. The correction moves calls in one direction only: 329 dauer-decreased calls become maintained and 107 maintained calls become dauer-increased. (D) Overlap of wiring and proximity classifications with three dauers (left; wiring consensus from dauer 1, dauer 2 and dauer 4, proximity consensus from dauer 1, dauer 2 and dauer 3; identical to Figure 4G) and with the two dauers that have both measures (right; dauer 1 and dauer 2 only). In both, most wiring changes occur between maintained proximity partners (236 of 340, 69 %, and 277 of 390, 71 %). (E) Classification at four proximity change thresholds, 1 natural-log unit (2.7-fold; used in this study), 2 (7.4-fold), 2.25 (9.5-fold) and 3 (20-fold) units, all on the offset-corrected scores. Left panels: mean proximity score of each class pair in dauers against non-dauers (geometric means; contacts below the 10-point detection floor enter the mean as zero on the log scale, and means below 10 points are drawn on the n.d. line). Pairs classified as dauer-increased are red, dauer-decreased blue and maintained grey; variable pairs are not shown. The shaded band spans the threshold on either side of the diagonal; a pair is called changed only if, in addition, every dauer score lies above (or below) every non-dauer score. Middle-left panels: the wiring x neighborhood proximity table of Figure 4G with the proximity classes recomputed at each threshold; pairs verified by EM inspection keep their class at every threshold. Middle-right panels: distribution of compound proximity PC loadings (as Figure 4I) for each proximity class at each threshold. Right panels: for the 973 connections classified in both modalities, the observed number of connections in each wiring x proximity combination (circles, coloured by wiring class; zero counts as open circles at the bottom) against the number expected if the two classifications were independent (open squares), grouped by proximity class. Wiring and proximity changes co-occur more often than expected at every threshold (Fisher’s exact test on changed versus unchanged connections: 1 unit, odds ratio 5.9, p = 2 x 10^-21^; 2 units, 13, p = 1 x 10^-19^; 2.25 units, 18, p = 2 x 10^-20^; 3 units, 19, p = 3 x 10^-16^), yet most wiring changes (69 %, 82 %, 83 % and 87 % of 340) take place between maintained proximity partners.

**Figure S5:**
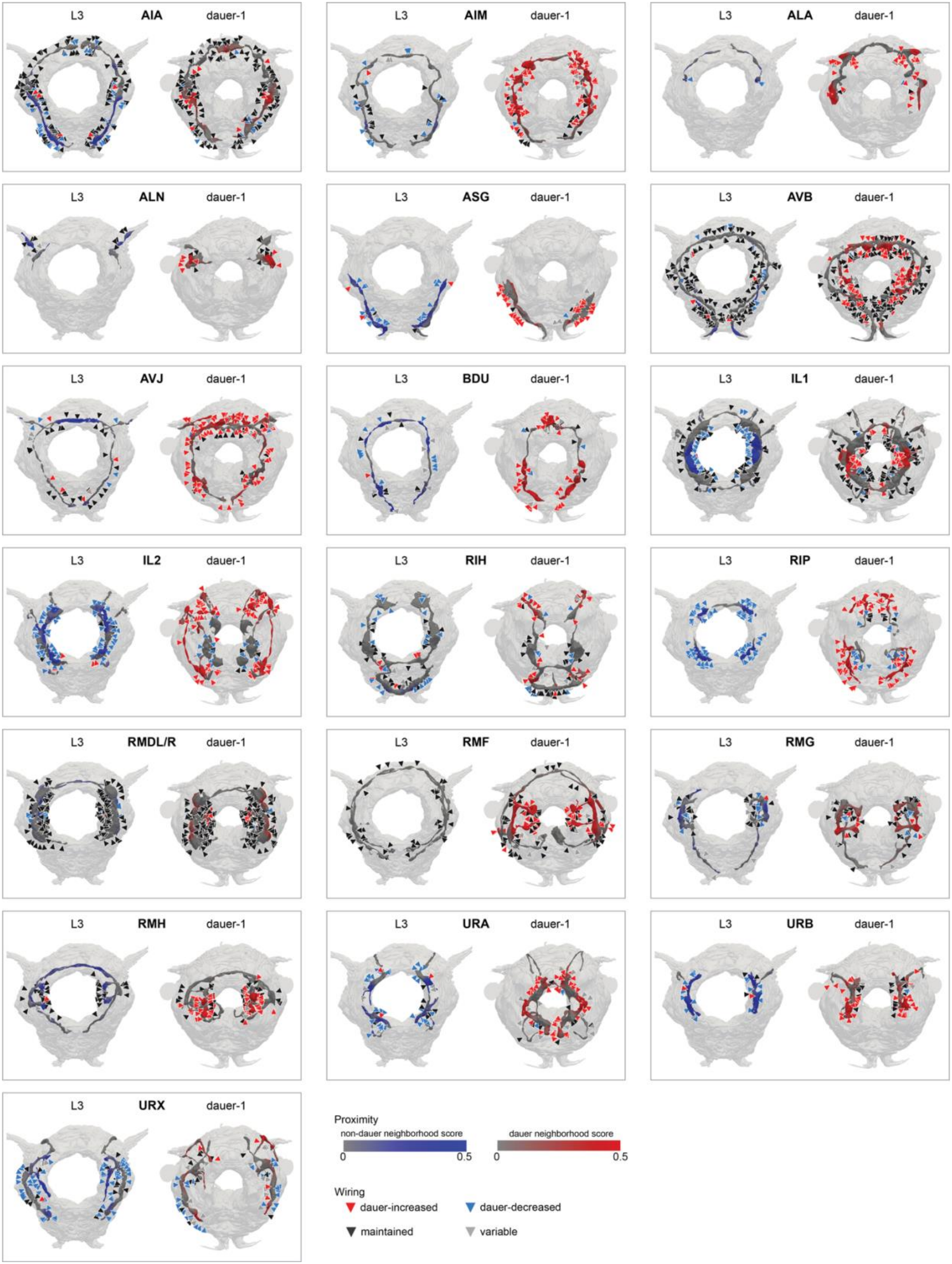
Neurite morphological changes of a subset of neuron classes contribute to some wiring changes in dauers. A selection of neurite morphological differences between non-dauers and dauers. Neuron shading indicates dauer-related or non-dauer neighborhood scores. A dauer neighborhood score is the portion of neighbor points from cells with dauer-increased proximity; a non-dauer neighborhood score is the portion of points from cells with dauer-decreased proximity. Neurite regions with more dauer-state neighbors are thus highlighted by high dauer scores, whereas regions with more non-dauer-state neighbors highlighted by high non-dauer scores. Arrowheads represent wiring.

**Figure S6:**
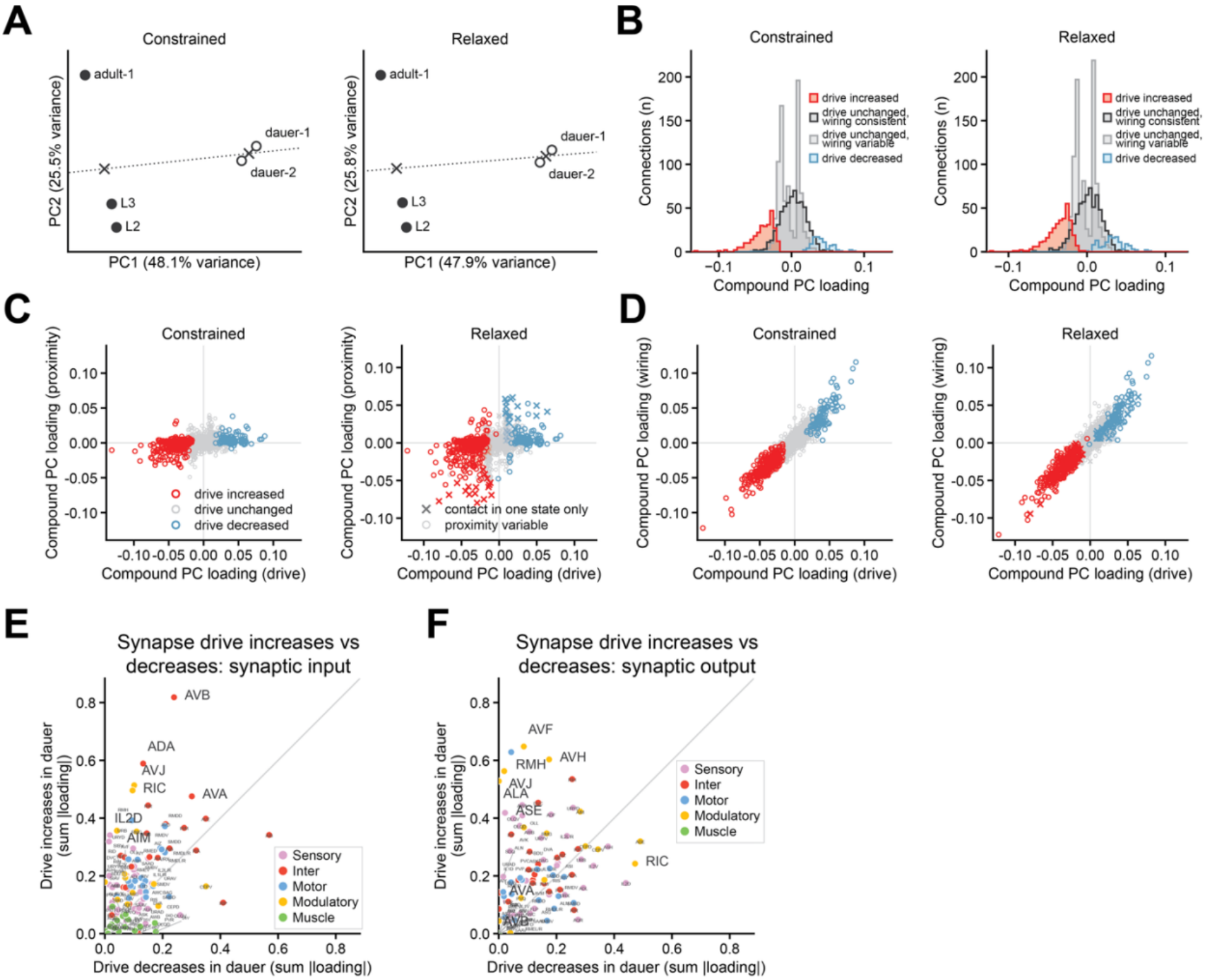
Synapse drive is changed in the dauer state. (A) PCA of dauer and non-dauer synapse drive scores with two methods. Shown in Figure 5 is the outcome of the constrained version, which includes only neuron pairs that have proximity in all datasets. The relaxed version assigns a 0 value to these pairs, so all proximity partners are included in the PCA, even if they are do not have proximity in all datasets, which includes all dauer and non-dauer specific proximities. This was not chosen for our main analyses as we could not assess latent synapse drives. Setting them to zero likely over-weights the contribution of state-specific proximities to synapse drive loading. (B) Histograms of the compound PC1 and PC2 loading values (coefficients) from constrained and relaxed PCA, categorized into dauer-increased, -decreased or maintained using a two-fold threshold with a requirement for rank consistency. (C) Comparison of compound loadings for synapse drive and proximity change using the constrained and relaxed methods. State-specific proximities are marked by ‘x’ and those with variable proximity have a degree of transparency. (D) Comparison of compound loadings for synapse drive and wiring change using the constrained and relaxed compound PC loading. State-specific proximities are marked by ‘x’ and those with variable proximity have a degree of transparency. (E) The sum of increases and decreases in drive for each neuron’s inputs. (F) The sum of increases and decreases in drive for each neuron’s outputs.

**Figure S7:**
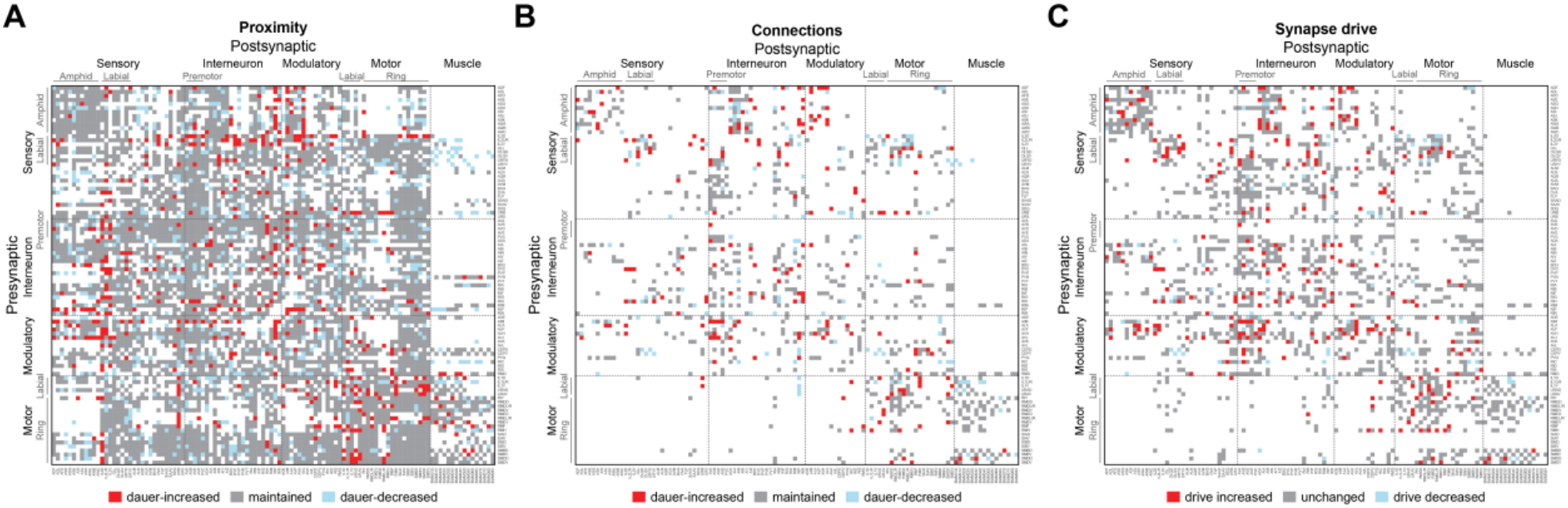
Proximity, connectivity and drive are differentially changed in dauers. Adjacency matrices showing dauer-increased, maintained and dauer-decreased classifications for pair connections in proximity (A), connectivity (B) and synapse drive (C). See Table 6.

**Figure S8:**
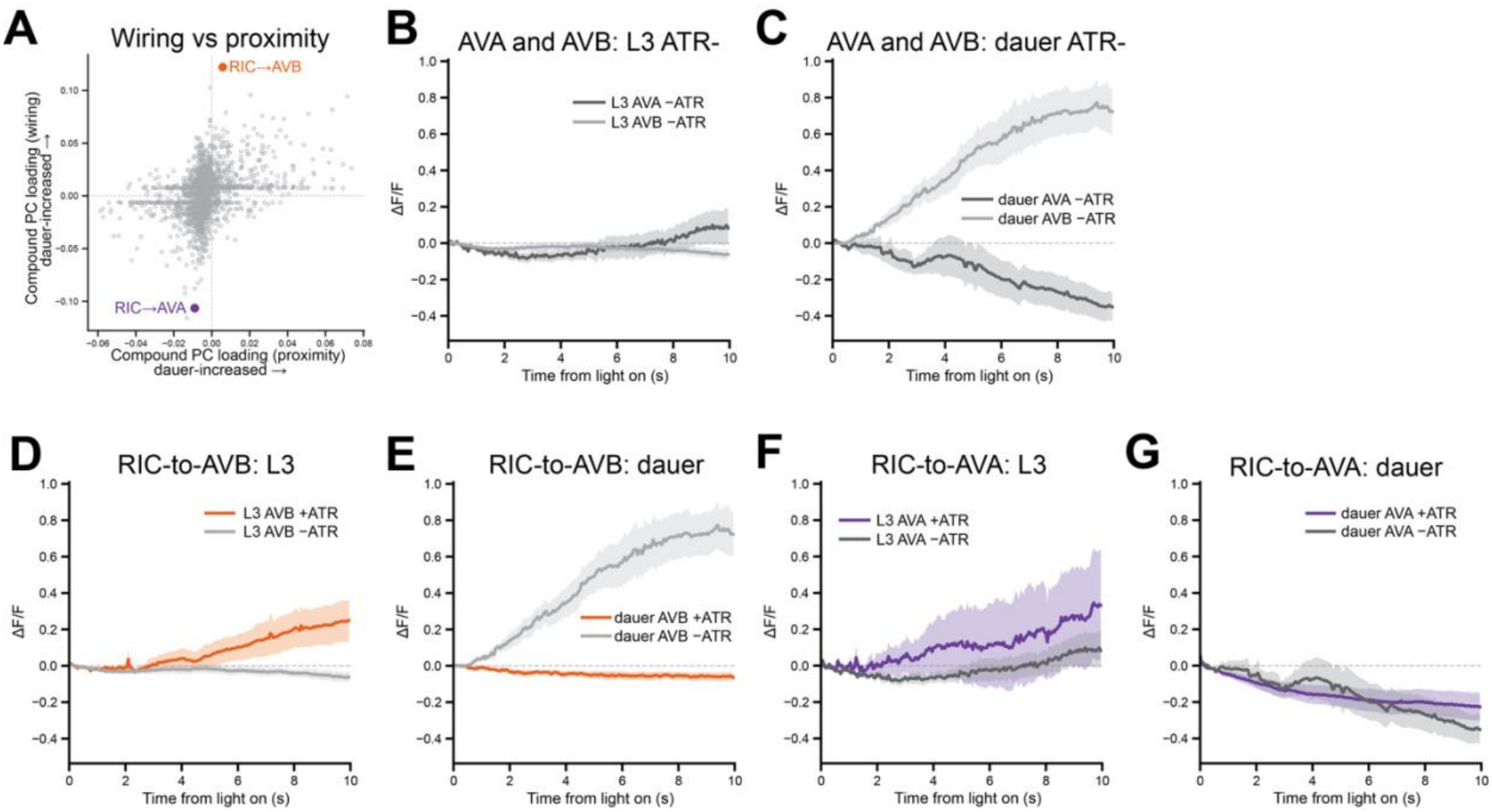
RIC changes its output to premotor interneurons in dauers. (A) Compound PC loading of wiring and proximity changes, with RIC-to-AVA and RIC-to-AVB connections highlighted. These connections show a small displacement in proximity-based PC loading and a large displacement in wiring. (B-G) Calcium imaging of AVA and AVB in immobilized L3 non-dauers and dauers, with and without RIC optogenetic activation. (B, C) Calcium imaging of AVA and AVB in immobilized L3 non-dauers (B) and dauers (C) expressing RIC chrimson, but without the ATR cofactor required for channel response to light. In L3 non-dauers AVA and AVB do not respond to light (B), whereas dauers exhibit a large change in AVA and AVB activity in response to light (C). The increase in AVB and decrease in AVA somatic calcium is suggestive of an attempt at forward locomotion, despite being immobilized. (D, E) With the ATR cofactor, optogenetic stimulation of RIC led to a delayed calcium increase in AVB in non-dauers (D), suggesting a multi-neuron or humoral path from RIC to AVB. However, in dauers, RIC stimulation abolished the dauer-specific AVB activation in response to illumination (E). (F) Stimulation of RIC in non-dauers led to variable responses in AVA somatic calcium, with a non-significant increase in the stimulation group. AVA was often activated during immobilization, reflecting a fictive escape response in non-dauer. (G) Stimulation of RIC in dauers had no impact on AVA somatic calcium.

## References

1. Kaiser, M. (2017). Mechanisms of Connectome Development. Trends Cogn. Sci. 21, 703–717. 10.1016/j.tics.2017.05.010.

2. Bargmann, C.I., and Marder, E. (2013). From the connectome to brain function. Nat. Methods 10, 483–490. 10.1038/nmeth.2451.

3. Marder, E. (2012). Neuromodulation of Neuronal Circuits: Back to the Future. Neuron 76, 1–11. 10.1016/j.neuron.2012.09.010.

4. Sanes, J.R., and Zipursky, S.L. (2020). Synaptic Specificity, Recognition Molecules, and Assembly of Neural Circuits. Cell 181, 536–556. 10.1016/j.cell.2020.04.008.

5. Moczek, A.P., Sultan, S., Foster, S., Ledón-Rettig, C., Dworkin, I., Nijhout, H.F., Abouheif, E., and Pfennig, D.W. (2011). The role of developmental plasticity in evolutionary innovation. Proc. R. Soc. B Biol. Sci. 278, 2705–2713. 10.1098/rspb.2011.0971.

6. Gilbert, S.F. (2001). Ecological Developmental Biology: Developmental Biology Meets the Real World. Dev. Biol. 233, 1–12. 10.1006/dbio.2001.0210.

7. Moran, N.A. (1992). The Evolutionary Maintenance of Alternative Phenotypes. Am. Nat. 139, 971–989.

8. Nijhout, H.F. (2003). Development and evolution of adaptive polyphenisms. Evol. Dev. 5, 9–18. 10.1046/j.1525-142X.2003.03003.x.

9. Sulston, J.E., and Horvitz, H.R. (1977). Post-embryonic cell lineages of the nematode, *Caenorhabditis elegans*. Dev. Biol. 56, 110–156. 10.1016/0012-1606(77)90158-0.

10. Sulston, J.E., Schierenberg, E., White, J.G., and Thomson, J.N. (1983). The embryonic cell lineage of the nematode Caenorhabditis elegans. Dev. Biol. 100, 64–119. 10.1016/0012-1606(83)90201-4.

11. Cassada, R.C., and Russell, R.L. (1975). The dauerlarva, a post-embryonic developmental variant of the nematode *Caenorhabditis elegans*. Dev. Biol. 46, 326–342. 10.1016/0012-1606(75)90109-8.

12. Golden, J.W., and Riddle, D.L. (1984). The *Caenorhabditis elegans* dauer larva: Developmental effects of pheromone, food, and temperature. Dev. Biol. 102, 368–378. 10.1016/0012-1606(84)90201-X.

13. White, J.G., Southgate, E., Thomson, J.N., and Brenner, S. (1986). The structure of the nervous system of the nematode Caenorhabditis elegans. Philos. Trans. R. Soc. Lond. B Biol. Sci. 314, 1–340. 10.1098/rstb.1986.0056.

14. Witvliet, D., Mulcahy, B., Mitchell, J.K., Meirovitch, Y., Berger, D.R., Wu, Y., Liu, Y., Koh, W.X., Parvathala, R., Holmyard, D., et al. (2021). Connectomes across development reveal principles of brain maturation. Nature 596, 257–261. 10.1038/s41586-021-03778-8.

15. Brittin, C.A., Cook, S.J., Hall, D.H., Emmons, S.W., and Cohen, N. (2021). A multi-scale brain map derived from whole-brain volumetric reconstructions. Nature 591, 105–110. 10.1038/s41586-021-03284-x.

16. Cook, S.J., Jarrell, T.A., Brittin, C.A., Wang, Y., Bloniarz, A.E., Yakovlev, M.A., Nguyen, K.C.Q., Tang, L.T.-H., Bayer, E.A., Duerr, J.S., et al. (2019). Whole-animal connectomes of both Caenorhabditis elegans sexes. Nature 571, 63–71. 10.1038/s41586-019-1352-7.

17. White, J.G., Albertson, D.G., and Anness, M. a. R. (1978). Connectivity changes in a class of motoneurone during the development of a nematode. Nature 271, 764–766. 10.1038/271764a0.

18. Lee, H., Choi, M., Lee, D., Kim, H., Hwang, H., Kim, H., Park, S., Paik, Y., and Lee, J. (2012). Nictation, a dispersal behavior of the nematode Caenorhabditis elegans, is regulated by IL2 neurons. Nat. Neurosci. 15, 107–112. 10.1038/nn.2975.

19. Fielenbach, N., and Antebi, A. (2008). C. elegans dauer formation and the molecular basis of plasticity. Genes Dev. 22, 2149–2165. 10.1101/gad.1701508.

20. Riddle, D.L., Swanson, M.M., and Albert, P.S. (1981). Interacting genes in nematode dauer larva formation. Nature 290, 668–671. 10.1038/290668a0.

21. Kimura, K.D., Tissenbaum, H.A., Liu, Y., and Ruvkun, G. (1997). daf-2, an Insulin Receptor-Like Gene That Regulates Longevity and Diapause in Caenorhabditis elegans. Science 277, 942–946. 10.1126/science.277.5328.942.

22. Mulcahy, B., Witvliet, D.K., Mitchell, J., Schalek, R., Berger, D.R., Wu, Y., Holmyard, D., Lu, Y., Ahamed, T., Samuel, A.D.T., et al. (2022). Post-embryonic remodeling of the *C. elegans* motor circuit. Curr. Biol. 32, 4645–4659.e3. 10.1016/j.cub.2022.09.065.

23. Sperry, R.W. (1963). Chemoaffinity in the orderly growth of nerve fiber patterns and connections*. Proc. Natl. Acad. Sci. 50, 703–710. 10.1073/pnas.50.4.703.

24. Sulston, J.E. (1976). Post-embryonic development in the ventral cord of Caenorhabditis elegans. Philos. Trans. R. Soc. Lond. B Biol. Sci. 275, 287–297. 10.1098/rstb.1976.0084.

25. Preibisch, S., Bahry, E., Sun, M., Wang, Y., and Myers, E.W. (2023). Entire C. elegans dauer transmission electron microscopy acquisition (e1370). (Janelia Research Campus. Dataset.). 10.25378/janelia.20376591.v1 https://doi.org/10.25378/janelia.20376591.v1.

26. Swanson, M.M., and Riddle, D.L. (1981). Critical periods in the development of the *Caenorhabditis elegans* dauer larva. Dev. Biol. 84, 27–40. 10.1016/0012-1606(81)90367-5.

27. Yemini, E., Lin, A., Nejatbakhsh, A., Varol, E., Sun, R., Mena, G.E., Samuel, A.D.T., Paninski, L., Venkatachalam, V., and Hobert, O. (2021). NeuroPAL: A Multicolor Atlas for Whole-Brain Neuronal Identification in *C. elegans*. Cell 184, 272–288.e11. 10.1016/j.cell.2020.12.012.

28. White, J.G., Southgate, E., Thomson, J.N., and Brenner, S. (1976). The structure of the ventral nerve cord of Caenorhabditis elegans. Philos. Trans. R. Soc. Lond. B Biol. Sci. 275, 327–348. 10.1098/rstb.1976.0086.

29. Garriga, G., Desai, C., and Horvitz, H.R. (1993). Cell interactions control the direction of outgrowth, branching and fasciculation of the HSN axons of Caenorhabditis elegans. Development 117, 1071–1087. 10.1242/dev.117.3.1071.

30. Li, C., and Chalfie, M. (1990). Organogenesis in C. elegans: Positioning of neurons and muscles in the egg-laying system. Neuron 4, 681–695. 10.1016/0896-6273(90)90195-L.

31. Yang, J.-B., Chen, R.-T., Chen, Y.-Y., Lin, Y.-H., and Chen, C.-H. (2025). Insulin and epidermal signals independently shape sexually dimorphic neurite branching in C. elegans. EMBO Rep. 26, 5859–5876. 10.1038/s44319-025-00608-0.

32. Euling, S., and Ambros, V. (1996). Reversal of cell fate determination in Caenorhabditis elegans vulval development. Development 122, 2507–2515. 10.1242/dev.122.8.2507.

33. Suo, S., Kimura, Y., and Tol, H.H.M.V. (2006). Starvation Induces cAMP Response Element-Binding Protein-Dependent Gene Expression through Octopamine–Gq Signaling in Caenorhabditis elegans. J. Neurosci. 26, 10082–10090. 10.1523/JNEUROSCI.0819-06.2006.

34. Liu, H., Qin, L.-W., Li, R., Zhang, C., Al-Sheikh, U., and Wu, Z.-X. (2019). Reciprocal modulation of 5-HT and octopamine regulates pumping via feedforward and feedback circuits in C. elegans. Proc. Natl. Acad. Sci. 116, 7107–7112. 10.1073/pnas.1819261116.

35. Churgin, M.A., McCloskey, R.J., Peters, E., and Fang-Yen, C. (2017). Antagonistic Serotonergic and Octopaminergic Neural Circuits Mediate Food-Dependent Locomotory Behavior in Caenorhabditis elegans. J. Neurosci. 37, 7811–7823. 10.1523/JNEUROSCI.2636-16.2017.

36. Liu, H., Wu, J.-J., Li, R., Wang, P.-Z., Huang, J.-H., Xu, Y., Zhao, J.-L., Wu, P.-P., Li, S.-J., and Wu, Z.-X. (2023). Disexcitation in the ASH/RIM/ADL negative feedback circuit fine-tunes hyperosmotic sensation and avoidance in Caenorhabditis elegans. Front. Mol. Neurosci. 16. 10.3389/fnmol.2023.1101628.

37. Gaglia, M.M., and Kenyon, C. (2009). Stimulation of Movement in a Quiescent, Hibernation-Like Form of Caenorhabditis elegans by Dopamine Signaling. J. Neurosci. 29, 7302–7314. 10.1523/JNEUROSCI.3429-08.2009.

38. Lu, Y., Ahamed, T., Mulcahy, B., Meng, J., Witvliet, D., Guan, S.A., Holmyard, D., Hung, W., Wen, Q., Chisholm, A.D., et al. (2022). Extrasynaptic signaling enables an asymmetric juvenile motor circuit to produce symmetric undulation. Curr. Biol. 32, 4631–4644.e5. 10.1016/j.cub.2022.09.002.

39. Tekieli, T., Yemini, E., Nejatbakhsh, A., Wang, C., Varol, E., Fernandez, R.W., Masoudi, N., Paninski, L., and Hobert, O. (2021). Visualizing the organization and differentiation of the male-specific nervous system of C. elegans. Development 148, dev199687. 10.1242/dev.199687.

40. Yim, H., Choe, D.T., Bae, J.A., Choi, M., Kang, H.-M., Nguyen, K.C.Q., Ahn, S., Bahn, S., Yang, H., Hall, D.H., et al. (2024). Comparative connectomics of dauer reveals developmental plasticity. Nat. Commun. 15, 1546. 10.1038/s41467-024-45943-3.

41. Katz, L.C., and Shatz, C.J. (1996). Synaptic activity and the construction of cortical circuits. Science 274, 1133–1138. 10.1126/science.274.5290.1133.

42. Hubel, D.H., and Wiesel, T.N. (1970). The period of susceptibility to the physiological effects of unilateral eye closure in kittens. J. Physiol. 206, 419–436. 10.1113/jphysiol.1970.sp009022.

43. Anstey, M.L., Rogers, S.M., Ott, S.R., Burrows, M., and Simpson, S.J. (2009). Serotonin mediates behavioral gregarization underlying swarm formation in desert locusts. Science 323, 627–630. 10.1126/science.1165939.

44. Ott, S.R., and Rogers, S.M. (2010). Gregarious desert locusts have substantially larger brains with altered proportions compared with the solitarious phase. Proc. Biol. Sci. 277, 3087–3096. 10.1098/rspb.2010.0694.

45. Burmeister, S.S., Jarvis, E.D., and Fernald, R.D. (2005). Rapid Behavioral and Genomic Responses to Social Opportunity. PLOS Biol. 3, e363. 10.1371/journal.pbio.0030363.

46. Muscedere, M.L., and Traniello, J.F.A. (2012). Division of labor in the hyperdiverse ant genus Pheidole is associated with distinct subcaste- and age-related patterns of worker brain organization. PloS One 7, e31618. 10.1371/journal.pone.0031618.

47. Sebé-Pedrós, A., Tanay, A., Lawniczak, M.K.N., Arendt, D., Aerts, S., Archibald, J., Arnone, M.I., Blaxter, M., Cleves, P., Coelho, S.M., et al. (2025). The Biodiversity Cell Atlas: mapping the tree of life at cellular resolution. Nature 645, 877–885. 10.1038/s41586-025-09312-4.

48. Ogg, S., Paradis, S., Gottlieb, S., Patterson, G.I., Lee, L., Tissenbaum, H.A., and Ruvkun, G. (1997). The Fork head transcription factor DAF-16 transduces insulin-like metabolic and longevity signals in C. elegans. Nature 389, 994–999. 10.1038/40194.

49. Lin, K., Dorman, J.B., Rodan, A., and Kenyon, C. (1997). daf-16: An HNF-3/forkhead Family Member That Can Function to Double the Life-Span of Caenorhabditis elegans. Science 278, 1319–1322. 10.1126/science.278.5341.1319.

50. Sulston, J.E., Albertson, D.G., and Thomson, J.N. (1980). The *Caenorhabditis elegans* male: Postembryonic development of nongonadal structures. Dev. Biol. 78, 542–576. 10.1016/0012-1606(80)90352-8.

51. Molina-García, L., Lloret-Fernández, C., Cook, S.J., Kim, B., Bonnington, R.C., Sammut, M., O’Shea, J.M., Gilbert, S.P., Elliott, D.J., Hall, D.H., et al. (2020). Direct glia-to-neuron transdifferentiation gives rise to a pair of male-specific neurons that ensure nimble male mating. eLife 9, e48361. 10.7554/eLife.48361.

52. Sammut, M., Cook, S.J., Nguyen, K.C.Q., Felton, T., Hall, D.H., Emmons, S.W., Poole, R.J., and Barrios, A. (2015). Glia-derived neurons are required for sex-specific learning in C. elegans. Nature 526, 385–390. 10.1038/nature15700.

53. Getting, P.A. (1989). Emerging principles governing the operation of neural networks. Annu. Rev. Neurosci. 12, 185–204. 10.1146/annurev.ne.12.030189.001153.

54. Marder, E., and Bucher, D. (2007). Understanding circuit dynamics using the stomatogastric nervous system of lobsters and crabs. Annu. Rev. Physiol. 69, 291–316. 10.1146/annurev.physiol.69.031905.161516.

55. Hallem, E.A., Dillman, A.R., Hong, A.V., Zhang, Y., Yano, J.M., DeMarco, S.F., and Sternberg, P.W. (2011). A Sensory Code for Host Seeking in Parasitic Nematodes. Curr. Biol. 21, 377–383. 10.1016/j.cub.2011.01.048.

56. Hammarlund, M., Hobert, O., Miller, D.M., and Sestan, N. (2018). The CeNGEN Project: The Complete Gene Expression Map of an Entire Nervous System. Neuron 99, 430–433. 10.1016/j.neuron.2018.07.042.

57. Schackwitz, W.S., Inoue, T., and Thomas, J.H. (1996). Chemosensory Neurons Function in Parallel to Mediate a Pheromone Response in C. elegans. Neuron 17, 719–728. 10.1016/S0896-6273(00)80203-2.

58. Kaltdorf, K.V., Theiss, M., Markert, S.M., Zhen, M., Dandekar, T., Stigloher, C., and Kollmannsberger, P. (2018). Automated classification of synaptic vesicles in electron tomograms of C. elegans using machine learning. PLOS ONE 13, e0205348. 10.1371/journal.pone.0205348.

59. Ren, P., Lim, C.S., Johnsen, R., Albert, P.S., Pilgrim, D., and Riddle, D.L. (1996). Control of C. elegans larval development by neuronal expression of a TGF-beta homolog. Science 274, 1389–1391. 10.1126/science.274.5291.1389.

60. Jones, S.J., Riddle, D.L., Pouzyrev, A.T., Velculescu, V.E., Hillier, L., Eddy, S.R., Stricklin, S.L., Baillie, D.L., Waterston, R., and Marra, M.A. (2001). Changes in gene expression associated with developmental arrest and longevity in Caenorhabditis elegans. Genome Res. 11, 1346–1352. 10.1101/gr.184401.

61. Wang, J., and Kim, S.K. (2003). Global analysis of dauer gene expression in Caenorhabditis elegans. Development 130, 1621–1634. 10.1242/dev.00363.

62. Peckol, E.L., Troemel, E.R., and Bargmann, C.I. (2001). Sensory experience and sensory activity regulate chemosensory receptor gene expression in Caenorhabditis elegans. Proc. Natl. Acad. Sci. 98, 11032–11038. 10.1073/pnas.191352498.

63. Meng, J., Ahamed, T., Yu, B., Hung, W., EI Mouridi, S., Wang, Z., Zhang, Y., Wen, Q., Boulin, T., Gao, S., et al. (2024). A tonically active master neuron modulates mutually exclusive motor states at two timescales. Sci. Adv. 10, eadk0002. 10.1126/sciadv.adk0002.

64. Staniland, L.N. (1957). The Swarming of Rhabditid Eelworms in Mushroom Houses. Plant Pathol. 6, 61–62. 10.1111/j.1365-3059.1957.tb00775.x.

65. Félix, M.-A., and Braendle, C. (2010). The natural history of *Caenorhabditis elegans*. Curr. Biol. 20, R965–R969. 10.1016/j.cub.2010.09.050.

66. Le, T.A., Temmerman, L., and Roy, C. (2025). Nictation behavior in nematodes. BMC Biol. 23, 356. 10.1186/s12915-025-02443-0.

67. Schroeder, N.E., Androwski, R.J., Rashid, A., Lee, H., Lee, J., and Barr, M.M. (2013). Dauer-Specific Dendrite Arborization in C. elegans Is Regulated by KPC-1/Furin. Curr. Biol. 23, 1527–1535. 10.1016/j.cub.2013.06.058.

68. Androwski, R.J., Flatt, K.M., and Schroeder, N.E. (2017). Phenotypic plasticity and remodeling in the stress-induced Caenorhabditis elegans dauer. WIREs Dev. Biol. 6, e278. 10.1002/wdev.278.

69. Androwski, R.J., Asad, N., Wood, J.G., Hofer, A., Locke, S., Smith, C.M., Rose, B., and Schroeder, N.E. (2020). Mutually exclusive dendritic arbors in C. elegans neurons share a common architecture and convergent molecular cues. PLOS Genet. 16, e1009029. 10.1371/journal.pgen.1009029.

70. Britz, S., Markert, S.M., Witvliet, D., Steyer, A.M., Tröger, S., Mulcahy, B., Kollmannsberger, P., Schwab, Y., Zhen, M., and Stigloher, C. (2021). Structural Analysis of the Caenorhabditis elegans Dauer Larval Anterior Sensilla by Focused Ion Beam-Scanning Electron Microscopy. Front. Neuroanat. 15. 10.3389/fnana.2021.732520.

71. Choe, D.T., Hall, D.H., Nguyen, K.C.Q., Choi, M., Bae, J.A., and Lee, J. (2026). Comparative connectomics reveals stage-specific gap junction rewiring that reshapes avoidance behavior. Preprint at bioRxiv, 10.64898/2026.05.28.728331 https://doi.org/10.64898/2026.05.28.728331.

72. Moyle, M.W., Barnes, K.M., Kuchroo, M., Gonopolskiy, A., Duncan, L.H., Sengupta, T., Shao, L., Guo, M., Santella, A., Christensen, R., et al. (2021). Structural and developmental principles of neuropil assembly in C. elegans. Nature 591, 99–104. 10.1038/s41586-020-03169-5.

73. White, J.G., Southgate, E., Thomson, J.N., and Brenner, S. (1983). Factors That Determine Connectivity in the Nervous System of Caenorhabditis elegans. Cold Spring Harb. Symp. Quant. Biol. 48, 633–640. 10.1101/SQB.1983.048.01.067.

74. Cook, S.J., Kalinski, C.A., and Hobert, O. (2023). Neuronal contact predicts connectivity in the *C. elegans* brain. Curr. Biol. 33, 2315–2320.e2. 10.1016/j.cub.2023.04.071.

75. Taylor, S.R., Olson, C., Ripoll-Sanchez, L., Valperga, G., McWhirter, R., Barney, S.T., Atkinson, A., Goel, S., Weinreb, A., Hardin, A., et al. (2026). A gene expression atlas of a juvenile nervous system. Preprint at bioRxiv, 10.1101/2025.11.21.689793 https://doi.org/10.1101/2025.11.21.689793.

76. Taylor, S.R., Santpere, G., Weinreb, A., Barrett, A., Reilly, M.B., Xu, C., Varol, E., Oikonomou, P., Glenwinkel, L., McWhirter, R., et al. (2021). Molecular topography of an entire nervous system. Cell 184, 4329–4347.e23. 10.1016/j.cell.2021.06.023.

77. Brenner, S. (1974). THE GENETICS OF CAENORHABDITIS ELEGANS. Genetics 77, 71–94. 10.1093/genetics/77.1.71.

78. Preusser, F., Neuschulz, A., Junker, J.P., Rajewsky, N., and Preibisch, S. (2022). Long-term imaging reveals behavioral plasticity during C. elegans dauer exit. BMC Biol. 20, 277. 10.1186/s12915-022-01471-4.

79. Mulcahy, B., Witvliet, D., Holmyard, D., Mitchell, J., Chisholm, A.D., Meirovitch, Y., Samuel, A.D.T., and Zhen, M. (2018). A Pipeline for Volume Electron Microscopy of the Caenorhabditis elegans Nervous System. Front. Neural Circuits 12. 10.3389/fncir.2018.00094.

80. Burel, A., Lavault, M.-T., Chevalier, C., Gnaegi, H., Prigent, S., Mucciolo, A., Dutertre, S., Humbel, B.M., Guillaudeux, T., and Kolotuev, I. (2018). A targeted 3D EM and correlative microscopy method using SEM array tomography. Development 145, dev160879. 10.1242/dev.160879.

81. Mladjenovic, S.M., Chandok, I.S., Darbandi, A., Nguyen, L.N.M., Stordy, B., Zhen, M., and Chan, W.C.W. (2024). 3D electron microscopy for analyzing nanoparticles in the tumor endothelium. Proc. Natl. Acad. Sci. 121, e2406331121. 10.1073/pnas.2406331121.

82. Schieber, N.L., Machado, P., Markert, S.M., Stigloher, C., Schwab, Y., and Steyer, A.M. (2017). Minimal resin embedding of multicellular specimens for targeted FIB-SEM imaging. Methods Cell Biol. 140, 69–83. 10.1016/bs.mcb.2017.03.005.

83. Cardona, A., Saalfeld, S., Schindelin, J., Arganda-Carreras, I., Preibisch, S., Longair, M., Tomancak, P., Hartenstein, V., and Douglas, R.J. (2012). TrakEM2 Software for Neural Circuit Reconstruction. PLOS ONE 7, e38011. 10.1371/journal.pone.0038011.

84. Suloway, C., Pulokas, J., Fellmann, D., Cheng, A., Guerra, F., Quispe, J., Stagg, S., Potter, C.S., and Carragher, B. (2005). Automated molecular microscopy: The new Leginon system. J. Struct. Biol. 151, 41–60. 10.1016/j.jsb.2005.03.010.

85. Saalfeld, S., Fetter, R., Cardona, A., and Tomancak, P. (2012). Elastic volume reconstruction from series of ultra-thin microscopy sections. Nat. Methods 9, 717–720. 10.1038/nmeth.2072.

86. Saalfeld, S., Cardona, A., Hartenstein, V., and Tomančák, P. (2009). CATMAID: collaborative annotation toolkit for massive amounts of image data. Bioinformatics 25, 1984–1986. 10.1093/bioinformatics/btp266.

87. Berger, D.R., Seung, H.S., and Lichtman, J.W. (2018). VAST (Volume Annotation and Segmentation Tool): Efficient Manual and Semi-Automatic Labeling of Large 3D Image Stacks. Front. Neural Circuits 12. 10.3389/fncir.2018.00088.

88. Pavarino, E.C., Yang, E., Dhanyasi, N., Wang, M.D., Bidel, F., Lu, X., Yang, F., Francisco Park, C., Bangalore Renuka, M., Drescher, B., et al. (2023). mEMbrain: an interactive deep learning MATLAB tool for connectomic segmentation on commodity desktops. Front. Neural Circuits 17. 10.3389/fncir.2023.952921.

89. Bidel, F., Meirovitch, Y., Schalek, R.L., Lu, X., Pavarino, E.C., Yang, F., Peleg, A., Wu, Y., Shomrat, T., Berger, D.R., et al. (2023). Connectomics of the Octopus vulgaris vertical lobe provides insight into conserved and novel principles of a memory acquisition network. eLife 12, e84257. 10.7554/eLife.84257.

90. Kawano, T., Po, M.D., Gao, S., Leung, G., Ryu, W.S., and Zhen, M. (2011). An Imbalancing Act: Gap Junctions Reduce the Backward Motor Circuit Activity to Bias C. elegans for Forward Locomotion. Neuron 72, 572–586. 10.1016/j.neuron.2011.09.005.

91. Schalek, R., Wilson, A., Lichtman, J., Josh, M., Kasthuri, N., Berger, D., Seung, S., Anger, P., Hayworth, K., and Aderhold, D. (2012). ATUM-based SEM for High-Speed Large-Volume Biological Reconstructions. Microsc. Microanal. 18, 572–573. 10.1017/S1431927612004710.

92. Knoll, M., and Ruska, E. (1932). Das Elektronenmikroskop. Z. Phys. 78, 318–339. 10.1007/BF01342199.

93. Knott, G., Marchman, H., Wall, D., and Lich, B. (2008). Serial Section Scanning Electron Microscopy of Adult Brain Tissue Using Focused Ion Beam Milling. J. Neurosci. 28, 2959–2964. 10.1523/JNEUROSCI.3189-07.2008.

